# Cross-Species Propagation of Aβ-Amyloids Reveals Conformational Adaptation and Distinct Cerebral Deposition Phenotypes

**DOI:** 10.64898/2026.12.22.775981

**Authors:** Farjana Parvin, Johan N. K. Larsson, Sofie Nyström, Per Hammarström

## Abstract

Aβ-amyloid fibril structural polymorphism has important implications for the origins and pathological consequences of Alzheimer’s disease. Neuronal expression of human Aβ1-42 in transgenic *Drosophila* causes amyloidosis, reduced lifespan, and impaired movement. Intraneuronal Aβ1-42 aggregates are more neurotoxic than the extracellular rigid fibrils originating from glial cells, and the two display distinct polymorphic morphologies and staining patterns. We therefore asked whether Aβ1-42 fibril structures formed in these different cellular environments influence seeding of Aβ-amyloidosis. Fibril seeds taken directly from fly brains were active in transgenic APP23 mice *in vivo*. After amplification by *in vitro* seeding of recombinant monomeric AβM1-42, the seeds were even more active, and their effects depended on whether they originated from neurons or glia. Neuron-derived seeds induced more parenchymal plaques with distinct conformational and supramolecular signatures, whereas glia-derived seeds predominantly induced vascular amyloidosis. Thus, Aβ seeds from different cellular environments produced markedly different deposition phenotypes in a mammalian host after recombinant amplification. Structural templating was not the dominant mechanism. The data instead suggest the evolution of nascent strains.

## Introduction

Amyloid plaques and vascular amyloids in human Alzheimer’s disease (AD) consist of different variants of the Aβ peptide, with the most abundant being Aβ1-40 and Aβ1-42. The progression of AD appears intimately associated with propagation of Aβ-amyloidosis and this mechanism has afforded approval of three antibody treatments that remove Aβ-amyloid in patients ^1^. Transgenic mouse (tg-mouse) models with overproduction of human Aβ, such as APP23 mice ^2^, show progressive amyloid formation mimicking Aβ-amyloidosis in humans. To understand how different Aβ-fibril types or amyloid strains affect propagation of amyloidosis we recently showed that seeds from preformed fibrils of recombinant AβM1-40 and AβM1-42 (AβM = Aβ with an additional Met residue at the N-terminal) can efficiently accelerate amyloidosis *in vivo* in APP23 mice by intracranial inoculation in young mice. Both the amount of amyloid plaque and cerebral amyloid angiopathy (CAA) increased, and amyloid formation was accelerated compared to age matched controls. Furthermore, the parenchymal versus vascular amyloid tropism appeared changed rendering a large amount of CAA to be observed especially in mice challenged with AβM1-42 seeds ^3^.

*Drosophila* represents another broadly used transgenic model system to study neurodegenerative diseases including AD ^4^ ^5^ ^6^. Expression of human Aβ1-42 in neurons of the fly central nervous system (CNS) is toxic and cause shortened lifespan, progressive amyloidosis, and impaired locomotor behavior ^7^ ^8^ ^9^ ^10^ ^11^. Interestingly, expression of Aβ1-42 is neurotoxic while Aβ1-40 is not toxic in *Drosophila* ^11^. In that pairwise comparison Aβ1-40 does not accumulate while Aβ1-42 forms large amounts of amyloid in the flies, demonstrating the very different behavior of these peptides ^11^. The difference between the peptides is likely dictated by aggregation kinetics being faster for Aβ1-42 and thereby the effectiveness of proteostatic control systems to clear out the expressed Aβ1-40 peptide. We have previously shown that this difference is mediated by the C-terminal amino acid. Mutating the Ala42 to a charged amino acid (Asp, Arg) largely abolished aggregation and the associated neurotoxicity ^11^. It has furthermore been shown that Aβ1-42 toxicity is cell type specific. Five different driver lines expressing Aβ1-42 in most if not all neurons, motor neurons, glial cells, and eye all demonstrate amyloidosis and that flies expressing Aβ1-42 showed a reduced lifespan compared with control flies, however, in a cell type dependent manner ^12^ ^13^. Strong and progressive Aβ1-42 amyloidosis was also observed for *Drosophila* expressing the peptide in glial cells. Unexpectedly these flies had a mild disease phenotype. Interestingly, variations in Aβ1-42 fibril morphology *in vivo* were linked to the different cell expression systems and differing cytotoxicity despite comparable amyloid load ^12^. These findings prompted us to investigate if differences of Aβ1-42 fibril structural polymorphs dictated by these different *Drosophila* transgenic lines, merely differing in cell type expression, could influence seeding activity of Aβ-amyloid propagation in a well-used APP transgenic mouse model.

## Results

In *Drosophila*, expression of a transgene downstream of an upstream activation sequence (UAS) can be regulated by binding to the transcription factor Gal4 ^14^. Several different driver lines expressing Gal4 in a cell specific location are used ^12^. Herein we used nsyb-Gal4 (neuron) and repo-Gal4 (glia) for pan-neuronal and glial cell specific expression in the fly CNS. The UAS line was UAS-Aβ1-42 ^11^. Crosses of UAS-Aβ1-42 and Gal4 driver lines hence generate offspring expressing Aβ1-42 in the *Drosophila* CNS in neurons (nsyb) and glia (repo) respectively. The different properties of these two Aβ1-42 amyloid models in *Drosophila* were summarized in **sTable 1**.

First, we verified the amyloid pathology of the *Drosophila* lines using the amyloid dye hFTAA, a luminescent conjugated oligothiophene (LCO), on frozen fly head sections of 5 day old female flies. Amyloidosis was evident in both fly groups showing predominantly intracellular circular amyloid filling the neuronal soma in nsyb-Gal4 (neuron) (**Fig. 1A-A’**) and extracellular fibrous extended amyloidosis in repo-Gal4 (glia) UAS Aβ1-42 crosses (**Fig. 1B-B’**). Combined LCO staining with hFTAA and qFTAA in combination with hyper spectral imaging (**Fig. 1 A’**’ & **Fig. 1B’’**) verified previous data of significantly higher qFTAA/hFTAA fluorescence in repo-Gal4/UAS-Aβ1-42 than nsyb-Gal4/UAS-Aβ1-42 (**Fig. 1C**) indicating more mature or multifilament fibril packing in glial cell expressors.

**Figure 1.**
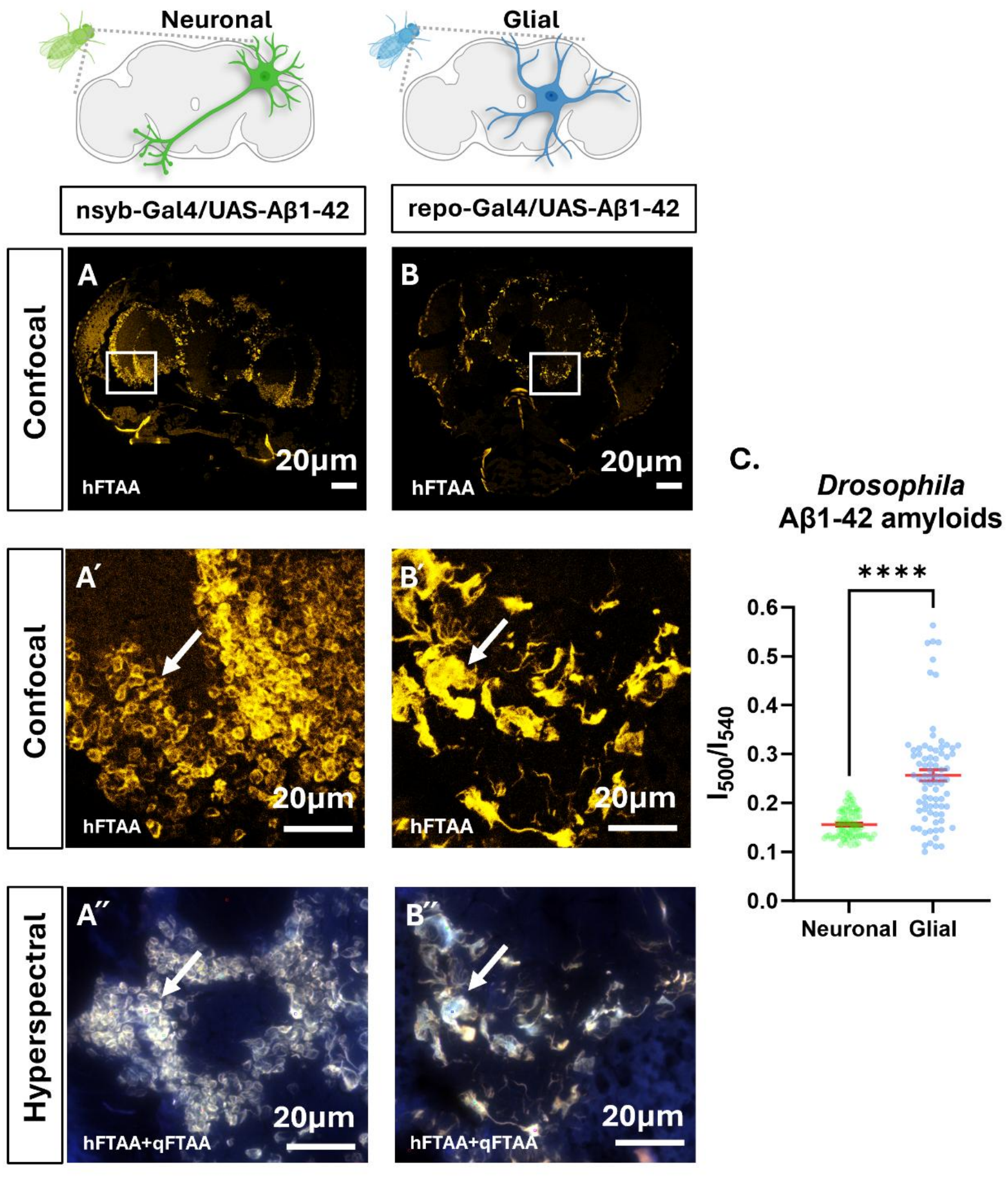
LCO staining of Aβ1-42 amyloidosis in transgenic *Drosophila*. Fly head sections at day 5 expressing Aβ1-42 in neurons (nsyb-Gal4/UAS-Aβ1-42) and glia cells (repo-Gal4/UAS-Aβ1-42) using the Gal4/UAS system. Top illustrations show the distribution of amyloidosis in a head cross section. A-A’ Distribution of Aβ1-42 amyloid in neuronal expressors by confocal fluorescence microscopy overview tile image showing wide-spread amyloidosis (A) and zoom in shows predominantly intracellular ring-shaped inclusions (A’). **A’’** hyperspectral fluorescence image using hFTAA + qFTAA double staining of the ring-shaped inclusions. **B-B’** Distribution of Aβ1-42 amyloid in glial expressors by confocal fluorescence microscopy overview tile image showing brain coverage of amyloidosis (B) and zoom in shows predominantly extracellular extended fibrous amyloid (**B’**). **B’’** hyperspectral fluorescence image using hFTAA + qFTAA double staining of the fibrous amyloid. **C.** Hyperspectral quantification of double stained (hFTAA+qFTAA) fluorescence ratio of qFTAA/hFTAA emission revealing significantly higher ratios for glial expressors than for neuronal expressors. An ordinary one-way ANOVA and Tukey´s multiple comparison test was performed in GraphPad Prism for statistical analysis ****p < 0.0001.

### Preparation and seeding activity of *Drosophila* Aβ1-42 isolates (Isolate N and Isolate G)

We prepared large amounts of head homogenate from 5 day nsyb-Gal4/UAS-Aβ1-42 and repo-Gal4/UAS-Aβ1-42 known to be full of Aβ1-42 amyloid ^12^. Head homogenate was pelleted by ultracentrifugation to isolate fibrils from each fly cross (**Fig. 2A**). The total concentration of Aβ1-42 was determined by solubilization in 5 M GuHCl and using the meso scale discovery (MSD) immunoassay (**Fig. 2B**). The total Aβ1-42 concentrations were 22 ± 14 nM for nsyb-Gal4/UAS-Aβ1-42 (neuron) and 21 ± 6 nM for repo-Gal4/UAS-Aβ1-42 (glia) respectively. These Aβ1-42 seeds will hereafter be called Isolate N (neuron) and Isolate G (glia) seeds from the respective *Drosophila* genotype.

**Figure 2.**
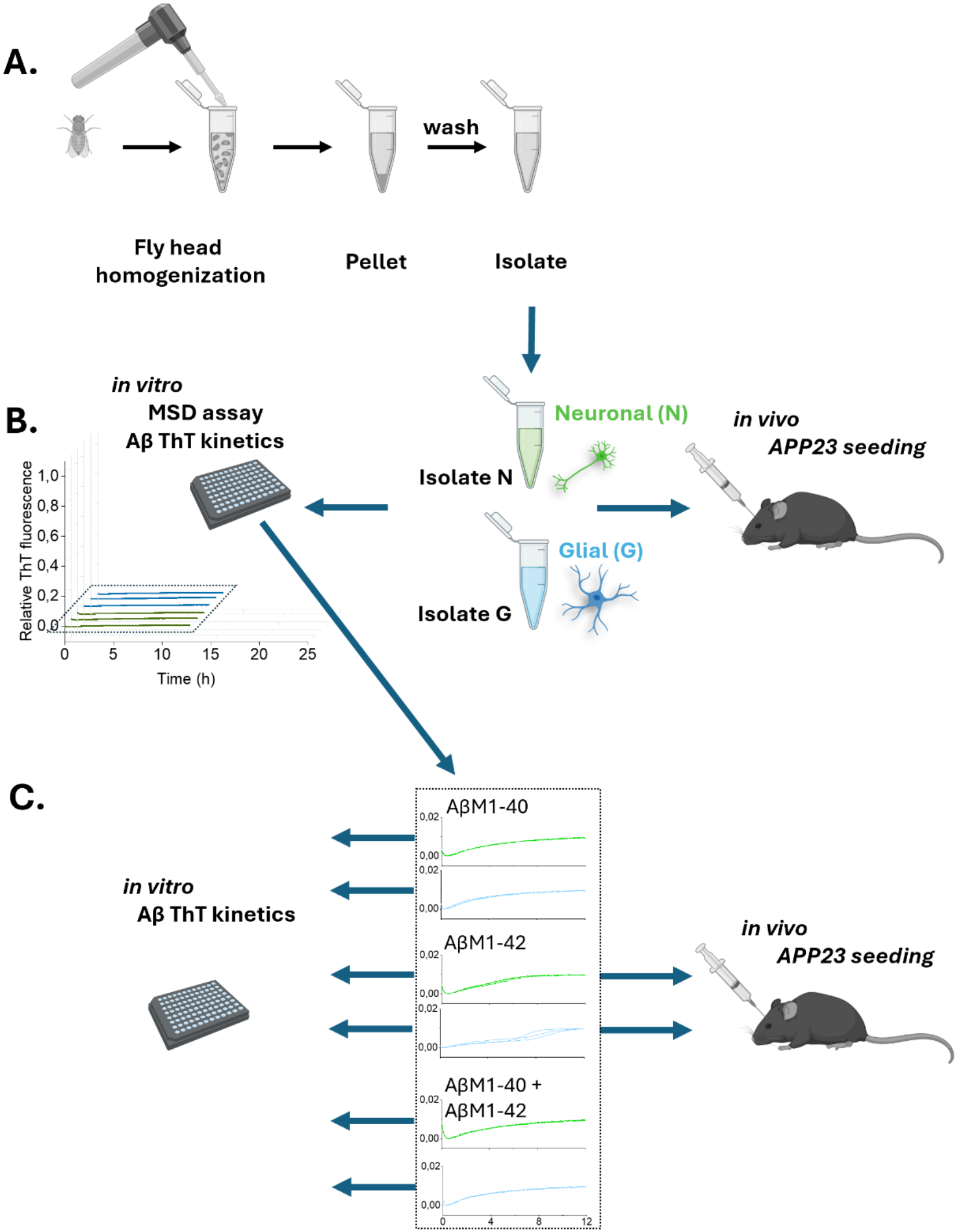
Overview of experimental workflow. **A.** Generation of Isolates from homogenates containing Aβ1-42 seeds from transgenic *Drosophila.* First homogenization of 1000 fly heads for each genotype was performed followed by centrifugation and wash steps. Homogenates were named from the cell specific expression genotypes: *Drosophila* nsyb-Gal4/UAS-Aβ1-42 (green) expressed in neurons = Isolate N, and repo-Gal4/UAS-Aβ1-42 (blue) expressed in glia = Isolate G. **B.** The homogenates were assayed for Aβ1-42 concentration (meso scale discovery (MSD), seeding activity of recombinant Aβ fibril formation by monitoring kinetics *in vitro* where ThT was heavily quenched shown by the low intensity kinetic graph. Isolate seeds were used for APP23 mouse inoculations *in vivo*. **C.** Isolate seeds from **B** were used for amplification by recombinant Aβ monomer (Fig. 4) and addition in a second round of fibril formation assay (**s**Fig. 1). Note that the ThT kinetics in **B** and **C** represent the same data where the bottom traces show zoomed-in y-axes.

Seeding activity of Isolate N and Isolate G seeds were assayed *in vitro* by fibril formation kinetic experiments of recombinant monomeric substrates AβM1-40, AβM1-42, and AβM1-40+AβM1-42 (3:1) fibril formation reactions as monitored by ThT fluorescence. However, Isolate seeds were deemed almost inactive in the ThT assay because the ThT signal appeared quenched and only reached ∼1% of the corresponding spontaneous fibril formation ThT intensity of the respective substrates (**Fig. 2B, C**).

Seeds from *Drosophila* prepped from neurons (Isolate N) or glia (Isolate G) were used for inoculation in young APP23 mice. For these experiments a total of ∼2 ng Aβ1-42 seeds were inoculated (20 μl of 21-22 nM Aβ1-42) by intracranial injection (**Fig. 3A**). After inoculation the mice were incubated for 6 months prior to sacrifice and imaging their brains for amyloidosis using hFTAA. APP23 mice inoculated with Isolate N and Isolate G seeds showed clear but small amounts of amyloidosis induced from both seeds (**Fig. 3B, C**), while control mice inoculated with vehicle were essentially devoid of amyloid at this age (see below).

**Figure 3.**
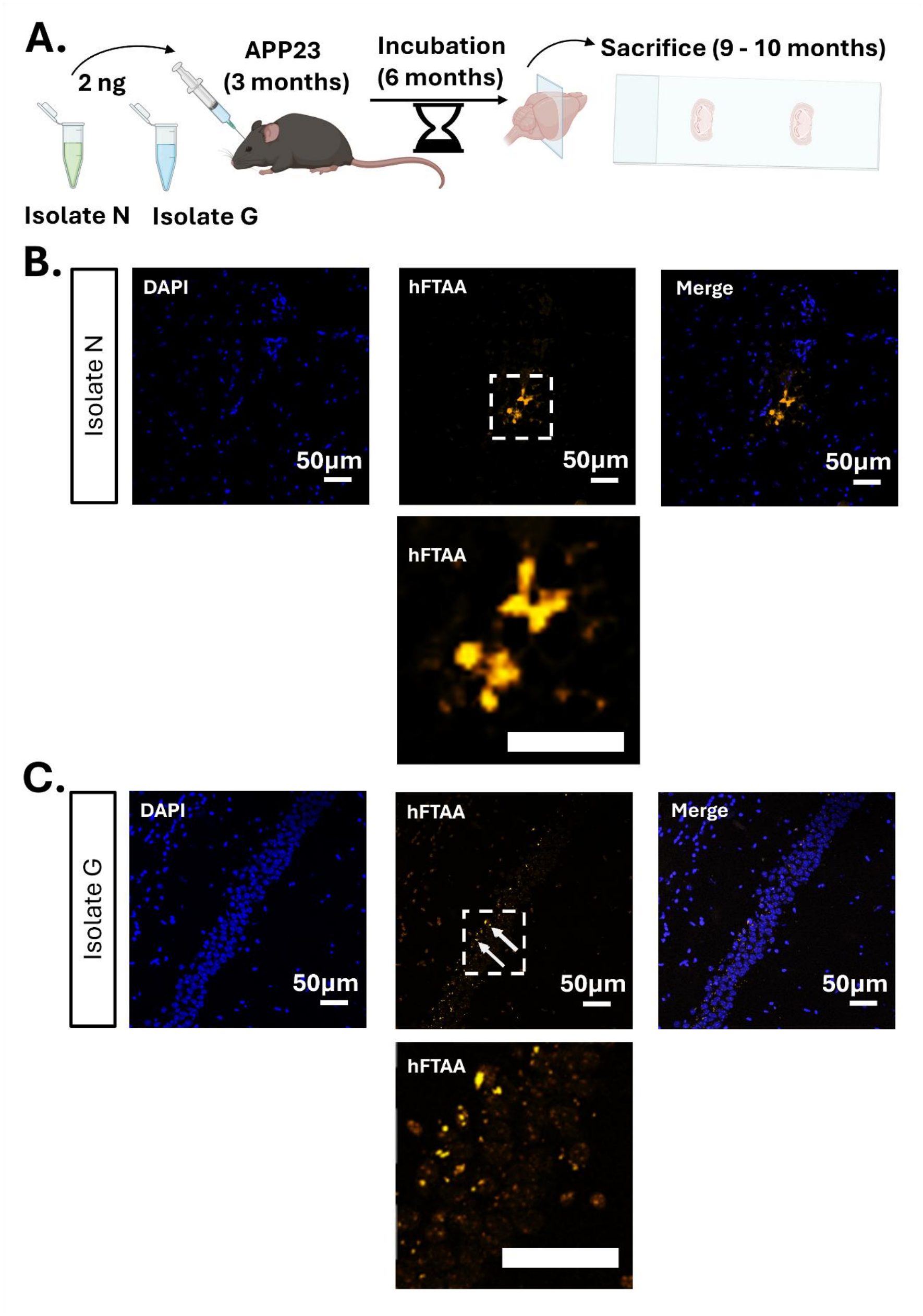
A. *In vivo* seeding of Isolate N and Isolate G seeds. Inoculation of APP23 mouse at 3 mo, incubation for 6 mo prior to sacrifice. **B.** Brain sections of APP23 mice seeded with Isolate N seeds. **C.** Brain sections of APP23 mice seeded with Isolate G seeds. Stained with hFTAA (orange) for amyloid and DAPI (blue) for cell nuclei.

### Seeding activity of amplified Aβ1-42 seeds (Seed N and Seed G)

To make more efficient seeds we formed amplified Aβ fibrils using *in vitro* reactions where 5 μM monomeric recombinant Aβ were first seeded with Isolate seeds and incubated for 12 h at 37 °C although the ThT intensity was very low (**Fig. 2 B, C**). These amplified seeds were thereafter used as seeds again for a second round of reactions to test their activity *in vitro* (**Fig. 2C**). These seeds showed strong seeding activity as determined by shortened lag-phases for all monomer substrate conditions (**sFig. 1**). Interestingly seeding activity of these second-generation seeds for AβM1-40+AβM1-42 was higher compared to previous experiments using pure recombinant AβM1-40+AβM1-42 seeds ^3^.

From our previous study we found the highest *in vivo* seeding activity were from recombinant AβM1-42 seeds, and the tg-*Drosophila* models used in this study expressed only Aβ1-42 ^12^. Hence encouraged by the *in vitro* seeding results, the 5 μM monomeric recombinant AβM1-42 seeded with Isolate N and Isolate G seeds incubated for 12 h at 37 °C *i.e.* amplified seeds, containing essentially only AβM1-42 were hereafter called Seed N and Seed G (**Fig. 4A**). Transmission electron microscopy imaging of sonicated samples showed the presence of long amyloid fibrils in both Seed N and Seed G preparations propagating from electron dense masses (**Fig. 4B**). Seed N and Seed G were then used for inoculation in APP23 mice *in vivo*. We used the model to study efficiency in the amount of amyloid plaque and CAA that form and the location of the amyloidosis throughout the APP23 mouse brain ^3^. As for the Isolate N and Isolate G seeds described before, young APP23 mice were inoculated. After inoculation the mice were incubated for 6 months prior to sacrifice (**Fig. 5A**). Three mice were used in each group. Twenty sections per mouse were stained with the pan-amyloid LCO dye hFTAA and was counterstained with DAPI for cell nuclei staining and were imaged with confocal microscopy. Representative images of Seed N and Seed G seeded APP23 mouse brains are shown in **Fig. 5B, C**. Both groups showed widespread amyloidosis with abundant plaque and vascular amyloidosis (CAA) throughout the brain. The comparison suggested that the number of amyloid lesions in mice seeded with Seed N appeared more extensive than that from Seed G (*cf.* **Fig. 5B and Fig. 5C**). The extent of amyloid appeared much higher for amplified Seeds than for Isolates (cf. **Fig. 3** and **Fig. 5** and side by side examples in **SFig. 2**).

**Figure 4.**
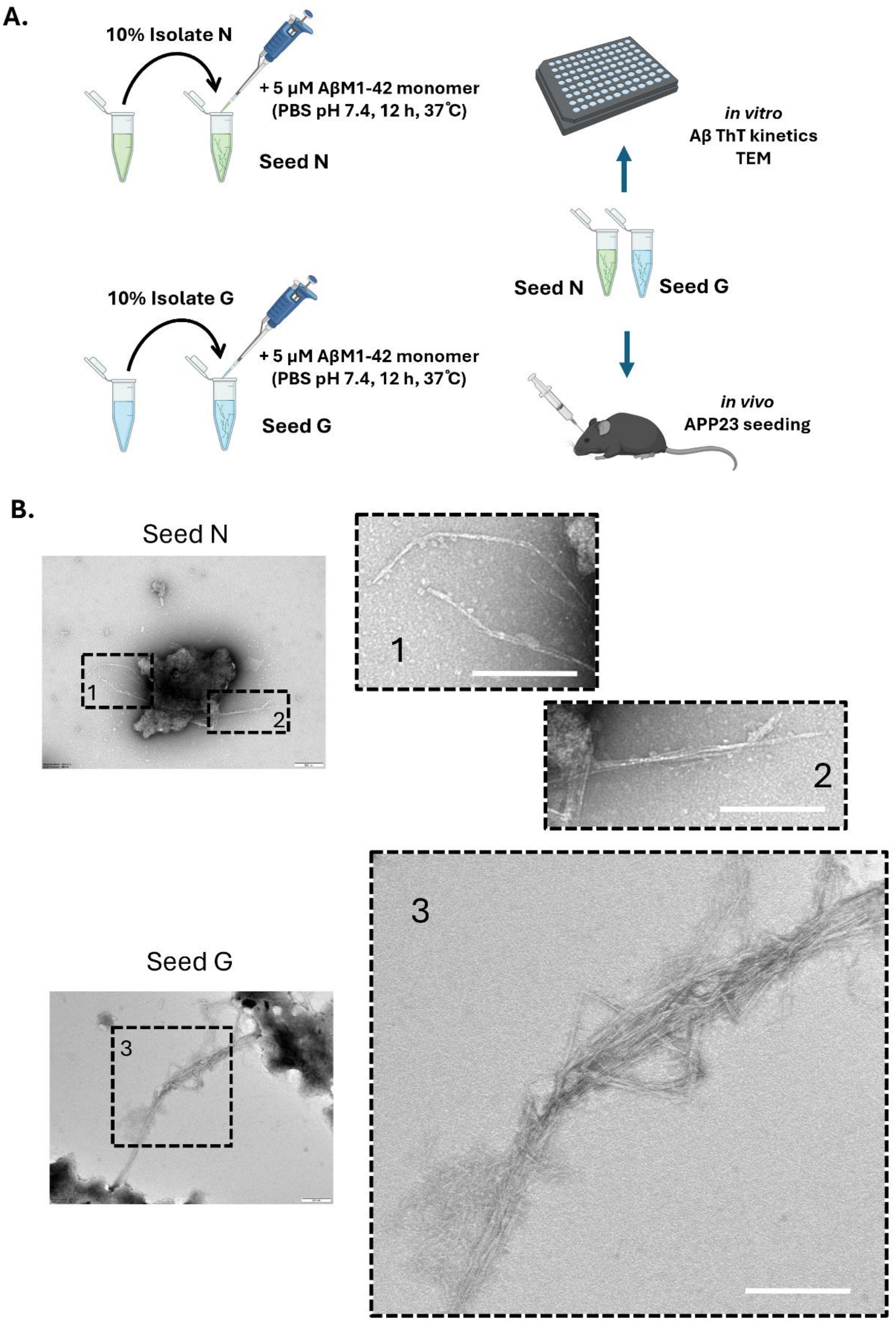
A. Preparation of Seed N and Seed G by *in vitro* fibril amplification of Isolates with recombinant **AβM1-42**. The corresponding preparations of amplified Seed N and Seed G were assayed for seeding activity *in vitro* by ThT fibril formation assay (sFig. 1) and *in vivo* by inoculation in APP23 tg-mice (Fig. 5). **B.** Negative stain transmission electron microscopy (TEM) images of Seed N and Seed G showing presence of straight fibrils in both samples with a high degree of multifilament bundling in Seed G. Scale bars 200 nm.

**Figure 5.**
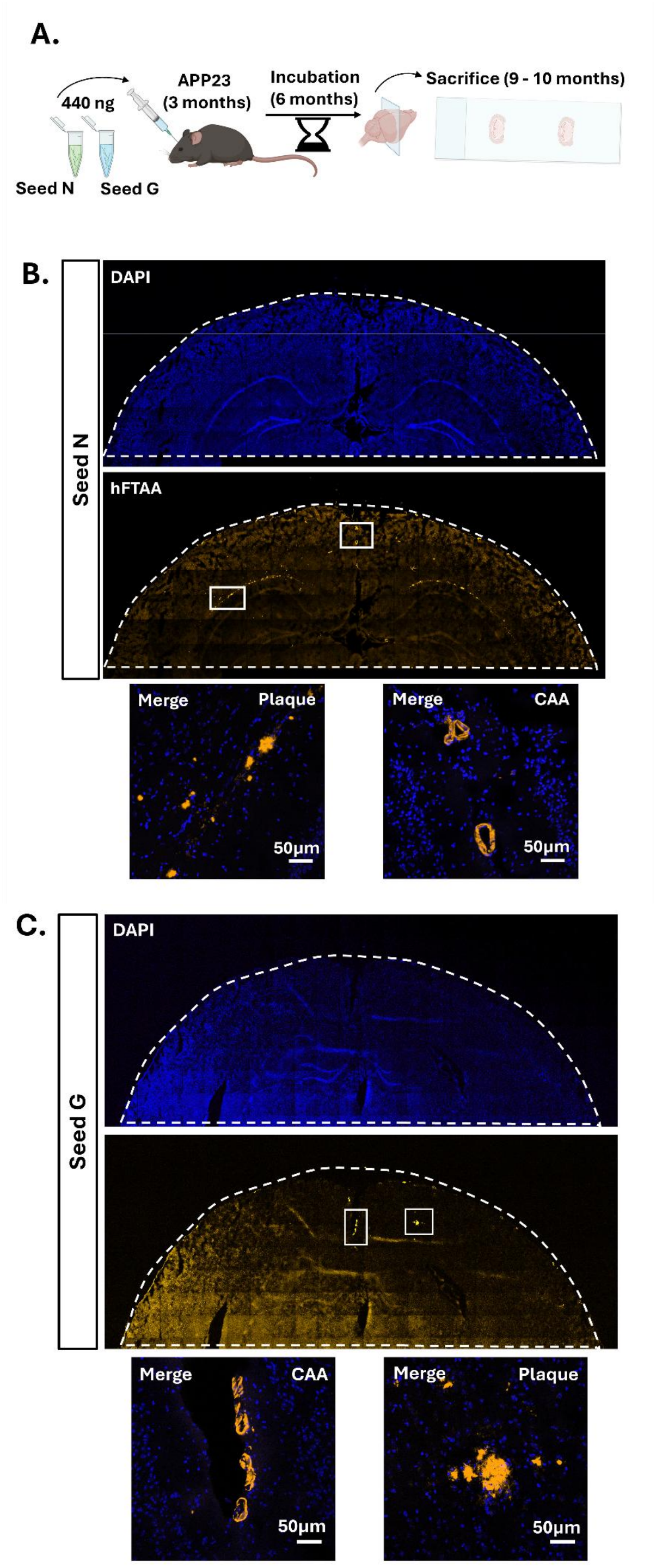
*In vivo* seeding with Seed N and Seed G AβM1-42 fibrils. **A.** Schematic outline of seeding experiments. Seed N and Seed G seeds prepared as in Fig. 4A (440 ng AβM1-42) were inoculated intracranially in young (3 Month) APP23 mice. Mice were incubating for 6 Mo prior to sacrifice and brain sectioning. **B.** Fluorescence micrographs of frozen histological sections of a representative brain from an APP23 mouse inoculated with Seed N seeds, stained with hFTAA for amyloid (orange) and DAPI (blue) for cell nuclei. Large amounts of amyloid plaque and CAA were observed in both hemispheres demonstrating spreading of amyloidosis within the brain. Zoomed in from the white squares in the overview micrograph display examples of typical CAA and amyloid plaque in the hippocampus. **C.** Fluorescence micrographs of histological sections of a representative brain from an APP23 mouse treated as in **A** with Seed G seeds, stained with hFTAA for amyloid (orange) and DAPI (blue) for cell nuclei. Amyloid plaque and CAA were observed both hemispheres demonstrating spreading of amyloidosis within the brain. Zoomed in from the white squares in the overview micrograph display examples of typical CAA and amyloid plaque.

The number of amyloid plaque and CAA were then determined for each group of mice in three ways. First the number of hFTAA positive amyloid aggregates used for the fluorescence intensity quantification was depicted for each individual mouse (**Fig. 6A)** showing the highest number of aggregates in Seed N followed by Seed G and recombinant AβM1-42 seeded mice. All the individual mice showed higher number of aggregates than mice inoculated with Isolate seeds. We then quantified the amyloidosis by measuring the fluorescence intensity ratio of hFTAA/DAPI. The amount of amyloid signal was significantly higher for amplified seeds than for Isolate seeds, which was similar to recombinant AβM1-42 seeds ^3^(**Fig. 6B**). The larger amyloid load by both measures reflected that 440 ng (Seed N, Seed G and recombinant) vs 2 ng (Isolates) Aβ1-42 were used for inoculation. Thereafter we counted all detectable hFTAA positive aggregates and classified them according to plaque size (larger or smaller than 10 μm) and vascular amyloid (CAA) deduced from morphology (**Fig. 6C-H**). All seeded mice showed increased number of aggregates compared to buffer (PBS) inoculated controls which were essentially devoid of amyloid, as expected at this age (9 mo) (**Fig. 6C**). In each pairwise comparison of seeds originating from the respective *Drosophila* seeds, the number of aggregates in the Isolate seeds were much lower than the amplified Seeds (**Fig. 6D-H**), with *e.g.* 164 aggregates for Isolate N compared with 4051 for Seed N. The distribution of amyloid lesions in Seed N was more extensive than that from Seed G showing a total of 1532 aggregates. The distributions of amyloid lesions were dependent on seed as illustrated by pie-charts (**Fig. 6C-H)**. Seed N produced more amyloid plaques than Seed G, which was dominated by CAA. In comparison with recombinant AβM1-42 fibril seeds the number of plaques compared to CAA was also higher in Seed N, which showed clear widespread distributions of hippocampal amyloid aggregates (**Fig. 5B and SFig. 2**).

**Figure 6.**
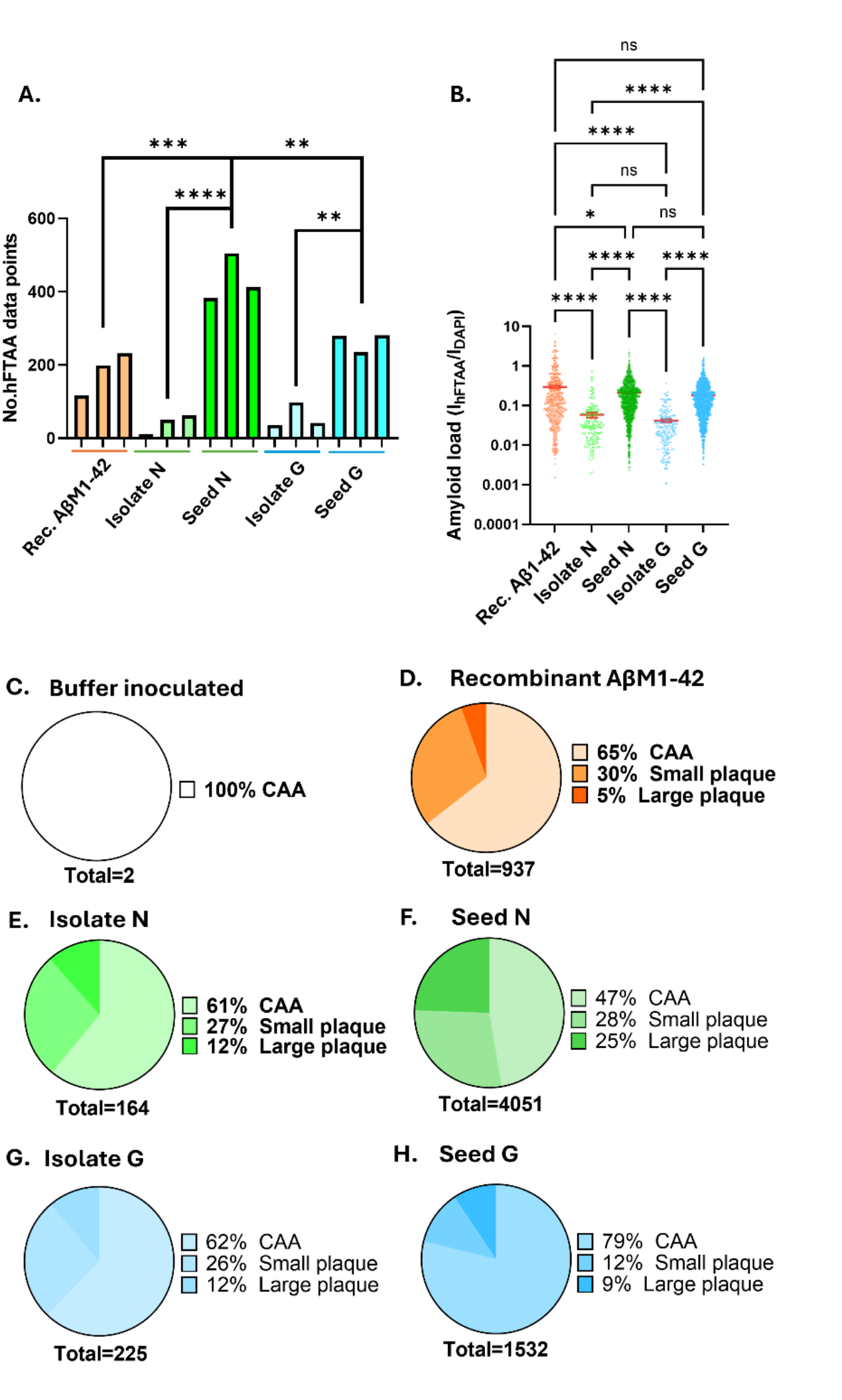
Amount and distribution of amyloid lesions in seeded APP23 mice. **A.** Number of hFTAA positive data points (amyloid marker) used in **B** depicted per individual mouse grouped according to inoculated seed and statistically compared as groups. **B.** Amyloid load determined by fluorescence intensity from hFTAA (amyloid) and DAPI (cell nuclei) for grouped mice data. An ordinary one-way ANOVA and Tukey´s multiple comparison test was performed in GraphPad Prism for statistical analysis in **A** and **B**, where *p < 0.05; **p < 0.01; ***p < 0.001; and ****p < 0.0001 and ns = nonsignificant. **C–H.** Pie charts of combined mice data depicting percentage of CAA, small plaque (<10 µm), large plaque >10 µm and total number of amyloid aggregates (hFTAA positive). Image data were counted from 20 sections per mouse by confocal microscopy. Mouse numbers: Recombinant AβM1-42 fibril seeds (n=3) (data from ^3^), Isolate N (n=3), Isolate G (n=3), and Seed N (n=3), Seed G (n=3). Buffer inoculated *i.e*. Phosphate buffered saline (PBS) inoculated (n=2) age matched APP23 mice were used as controls.

### Immunofluorescence of Aβ-amyloid plaque and CAA

APP23 mice seeded with Isolate seeds showed tiny plaque and amyloid overall were scarce compared to mice seeded with amplified Seeds. We hence continued to analyze the APP23 mouse brains seeded with amplified Seed N and Seed G. As in previous studies, the seeded mice showed small plaque compared to old APP23 mice. To verify that the amyloids in the seeded mice were composed of Aβ40 and/or Aβ42 we applied the pan-Aβ specific 4G8, and Aβ42-specific 12F4 antibodies. For amyloid staining we used hFTAA, and nuclei were counterstained with DAPI (**Fig. 7A-F**). An old APP23 mouse (22 months) was used as a positive control (**Fig. 7E-F**). Immunostaining of amyloid plaque in the seeded mice was weak but showed both 12F4 and 4G8 antibody reactivity suggesting presence of both Aβ40 and Aβ42 in the plaques (**Fig. 7A-D**). Seeds originating from Seed N rendered the plaque more positive with 4G8 than for Seed G, which were more positive with 12F4 (**Fig. 7A-D**). This observation suggested higher abundance of Aβ40 for Seed N seeded plaques and higher abundance of Aβ42 in plaques seeded with Seed G. The plaque in mice seeded with Seed G showed overall stronger relative positivity of Aβ42 than that detected within plaque in old APP23 mice (**Fig. 7D, F**). CAA in Seed N seeded mice showed stronger immunoreactivity for 4G8 than for 12F4 (**Fig. 8A-B**). CAA in Seed G seeded mice were positive with 4G8 and 12F4 (**Fig. 8C-D**). For Seed G seeded mice the immunoreactivity of CAA was indistinguishable from CAA in old APP23 mice with equal positivity for total Aβ and Aβ42 (*cf*. **Fig. 8C-D** and **Fig. 8E-F)**. As a further comparison we stained the very few CAA lesions that were found in young PBS inoculated control APP23 mice and observed hFTAA positive CAA colocalizing with immunostaining of 12F4 but not 4G8 suggesting that Aβ42 is initiating CAA amyloidosis in young APP23 mice (**SFig. 3)**.

**Figure 7.**
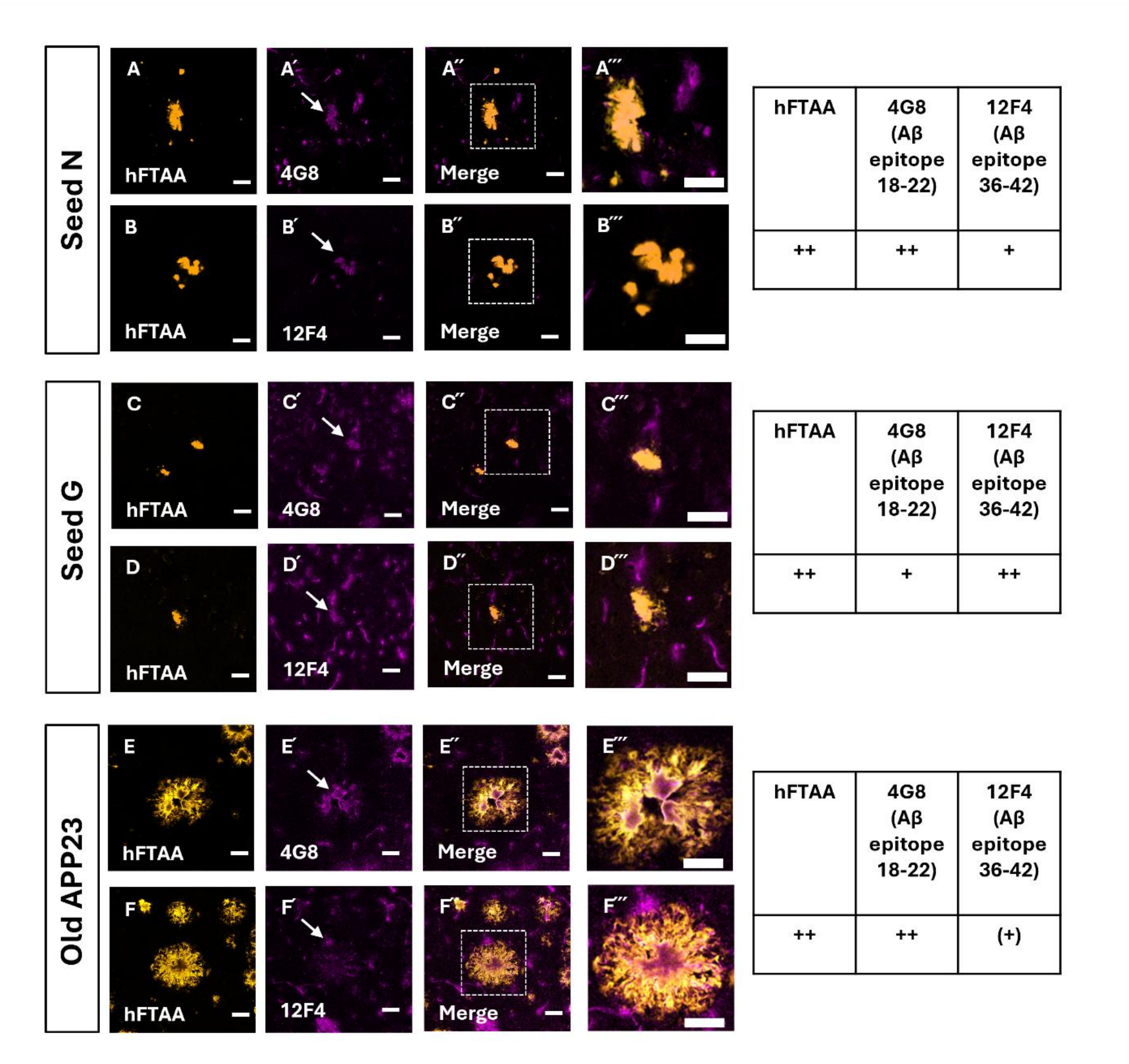
LCO and Aβ-antibody staining of plaques from seeded APP23 mice. Different seed-inoculated mice were stained with 4G8 (general Aβ antibody) and 12F4 (Aβ1-42 antibody) antibodies along with LCO. For each mouse group, the top panels (A-A’’’, C-C’’’, E-E’’’) display staining with the hFTAA and 4G8 antibody, while the bottom panels (B-B’’’, D-D’’’, F-F’’’) show staining with the hFTAA and 12F4 antibody. A white arrow indicates antibody staining in each panel (A’-F’). Panels A’’-F’’ represent merged views of all staining. Panels A’’’-F’’’ provide magnified views of the plaques. Scale bars represent 50 µm. A table adjacent to each seed group summarizes overall signal intensity, with “++” denoting high intensity, “+” indicating positive intensity, and “(+)” signifying signal intensity outside of the plaque. Old APP23 (22 Mo) used as positive control.

**Figure 8.**
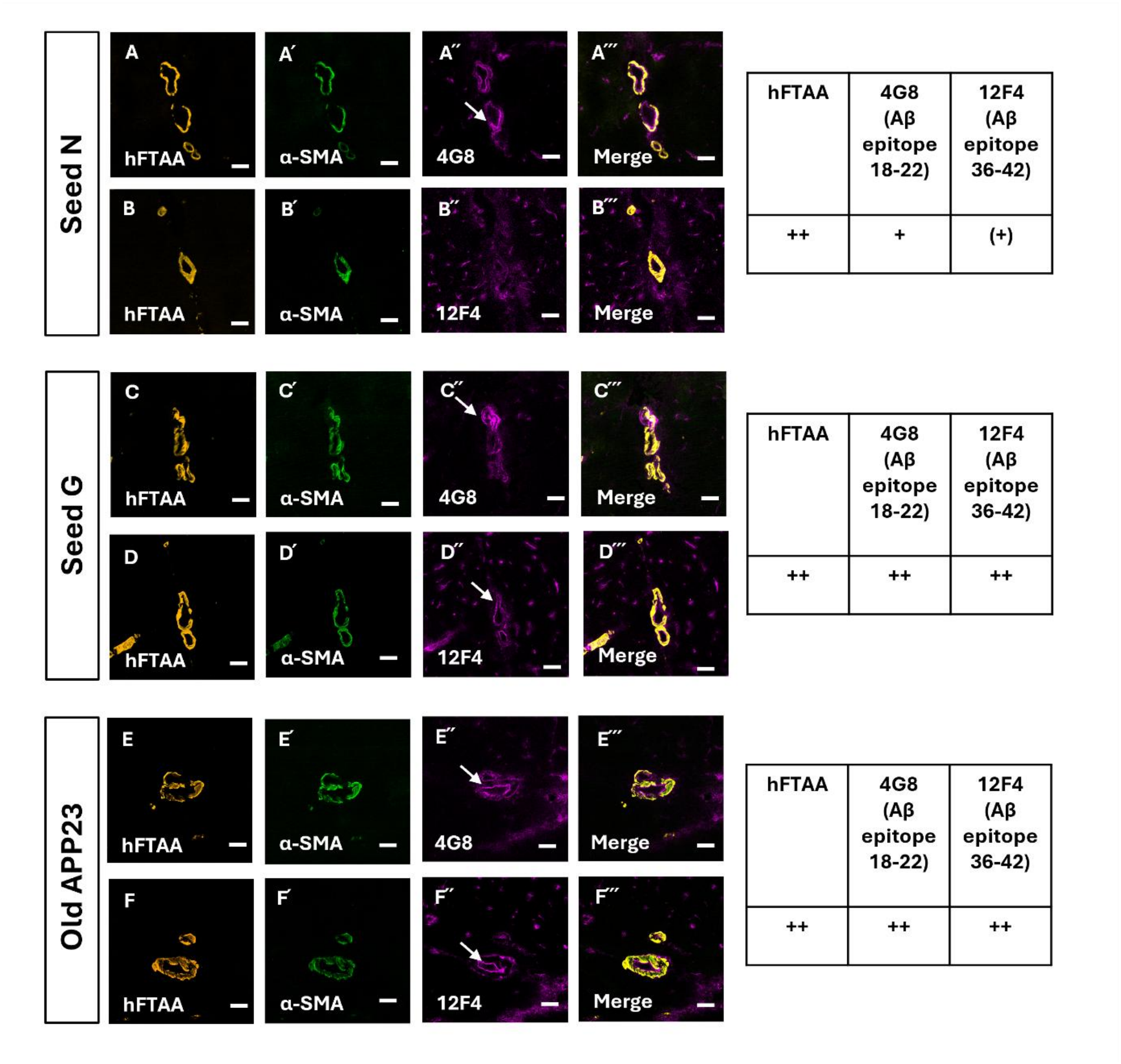
LCO and Aβ-antibody staining of CAA from seeded APP23 mice. Different seed-inoculated mice were stained with 4G8 and 12F4 antibodies along with LCO. α-smooth muscle actin antibody was used to visualize the smooth muscles in CAA. For each mouse group, the top panels (A-A’’’, C-C’’’, E-E’’’) display staining with the hFTAA, 4G8 and α-smooth muscle actin antibody, while the bottom panels (B-B’’’, D-D’’’, F-F’’’) show staining with the hFTAA, 12F4 and α-smooth muscle actin antibody. A white arrow indicates 4G8 and 12F4 antibody staining in each panel (A’’-F’’). Panels A’’’-F’’’ provide merged views of all staining. Scale bars represent 50 µm. A table adjacent to each seed group summarizes overall signal intensity, with “++” denoting high intensity and “+” indicating positive intensity, and “(+)” signifying signal intensity outside of the CAA. Old APP23 (22 Mo) used as positive control.

The immunofluorescence results suggested differences in Aβ-amyloid content, or conformation of epitope exposure, being seed dependent rendering us to further analyze the conformation within the amyloid using double LCO staining with hyperspectral fluorescence microscopy.

### Fluorescence discrimination of amyloid plaque and CAA depending on seed

To assess the fibril structure of amyloid deposits *in vivo* induced by the different seeds we applied amyloid staining and fluorescence hyperspectral microscopy to analyze Aβ plaque and CAA in the seeded mice. We assessed conformational or supramolecular signatures of the formed amyloid plaque using double staining with the LCOs qFTAA and hFTAA. Herein we use the fluorescence emission intensity ratios of qFTAA at 500 nm and hFTAA at 540 nm as a marker for selective staining by these two LCOs. We have previously shown that during aging APP23 mice evolve from hFTAA stained amyloid in young mice towards higher qFTAA stained core of the plaque. An age dependent transition occurs above 12 Mo of age ^15^. Here we used APP23 mice seeded with pure recombinant AβM1-42 fibril seeds as positive control (**Fig. 9A**). The plaque cores in recombinant AβM1-42 fibril seeded mice and Seed N seeded mice were showing a qFTAA/hFTAA fluorescence ratio at a higher level than that expected for a mouse of this young age (9 Mo) (**Fig. 9A**) ^15^. Most notably, plaque cores of Seed N seeded mice showed very high qFTAA/hFTAA ratios compared to Seed G seeded mice (**Fig. 9A**). We have shown that elevated Aβ40 accumulation correlates with high qFTAA/hFTAA ratios in aged mice ^15^. This correlated well with the immunofluorescence results suggesting that Aβ40 (by elevated 4G8 positivity) dominated the cores in Seed N compared to Seed G seeded mice. Notably, the plaque corona from the Seed N seeded mice also showed significantly elevated qFTAA/hFTAA ratios compared to Seed G and pure recombinant AβM1-42 seeded mice (**Fig. 9B**). LCO staining of CAA revealed that all seeded mice showed more similar levels of qFTAA/hFTAA ratios although Seed G seeded CAA were lower than Seed N and pure recombinant AβM1-42 seeds. For plaque cores and CAA the distribution of qFTAA/hFTAA rations were rather wide (**Fig. 9A** and **C**). The corresponding data for fluorescence emission ratios of qFTAA at 500 nm and hFTAA at 588 nm is shown in **SFig. 4.** The different seeded amyloid lesions showed the same relative fluorescence distributions as in **Fig. 9**. From the LCO staining data we were surprised that the qFTAA/hFTAA ratio was lower for amyloids originating from Seed G compared to amyloid in mice seeded by Seed N, because the opposite relationship of LCO staining of the originating *Drosophila* Aβ1-42 amyloid was evident in the fly brain. Therein the intracellular ring-shaped amyloid inclusions in neuronal expressing flies (nsyb-Gal4/Aβ1-42) were low and extended fibrous aggregates in glial expressing flies (repo-Gal4/Aβ1-42) and higher respectively (**Fig. 1C**).

**Figure 9.**
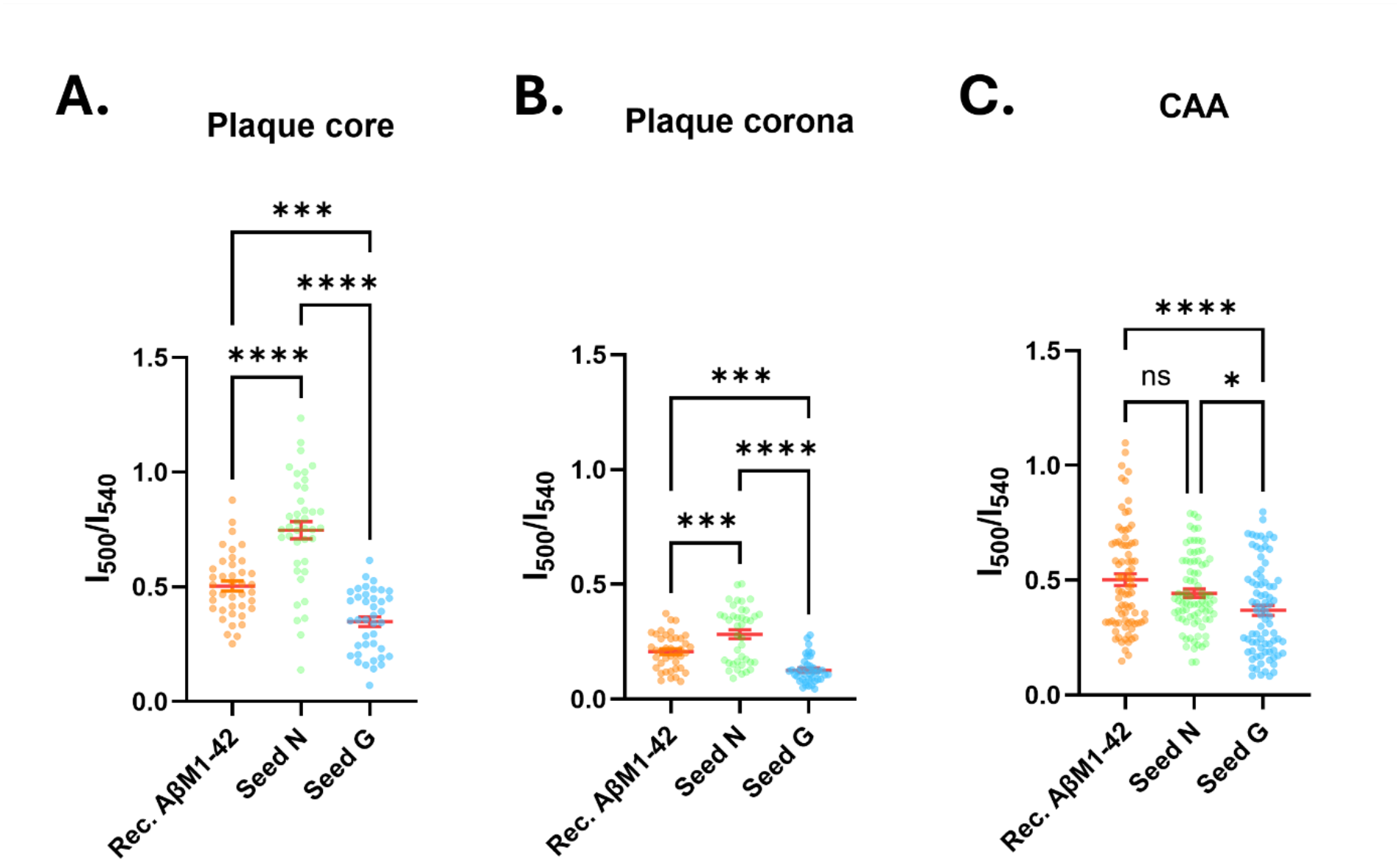
Amyloid polymorph profiles in seeded APP23 mice by LCO hyperspectral microscopy. Fluorescence intensity ratiometric plot of LCO stained amyloid plaque and CAA (qFTAA and hFTAA) from the region of interest (ROI) from **A.** plaque cores and **B.** corona, and **C.** CAA, from pure recombinant AβM1-42 seeds and seeded with Seed N and Seed G seeds. All mice were 9 Mo at sacrifice. The error bars represent SEM. The ratio of intensities at 500 and 540 nm (I_500_/I_540_), where 500 nm represents qFTAA emission and 540 nm represents hFTAA emission, respectively. An ordinary one-way ANOVA and Tukey´s multiple comparison test was performed in GraphPad Prism for statistical analysis, where *p < 0.05; **p < 0.01; ***p < 0.001; and ****p < 0.0001 and ns = nonsignificant. The corresponding data for ratio of intensities at 500 and 588 nm (I_500_/I_588_) is found in supporting information **S**Fig. 4.

As a complement to LCO staining we applied the X34 analogue amyloid dye NSB which is sensitive to the polarity of the local environment of the dye binding site ^3^ ^16^. Here we limited the comparisons to plaque and CAA respectively. Firstly, plaque stained with NSB in mice seeded with Seed N were significantly blue shifted (lower I_500_/I_462_ ratio) compared to plaque in mice seeded with Seed G (**Fig. 10A**). Plaque from both mouse groups seeded with either Seed N and G seeds deviated from pure recombinant AβM1-42 seeds moving in opposite directions (**Fig. 10A**), rendering plaque in Seed N seeded mice to overlap with those of old APP23 mice (**Fig. 10A**). For CAA the differences observed with NSB fluorescence were smaller, but noticeably both Seed N and G seeded mice were more blue-shifted (lower I_500_/I_462_ ratio) than mice seeded with pure recombinant AβM1-42 and old APP23 mice (**Fig. 10B**). Direct imaging of NSB stained *Drosophila* brains showed intracellular ring-shaped amyloid inclusions in nsyb-Gal4/Aβ1-42 flies and extended fibrous aggregates in repo-Gal4/Aβ1-42 flies as was observed with hFTAA showing that the NSB dye stains the same aggregate types as hFTAA (cf. **Fig 1** and **Fig. 10C**). The NSB spectra from the *Drosophila* amyloids within brain sections from flies were indistinguishable from each other showing strongly blue-shifted spectra (low I_500_/I_462_ ratios) (**Fig. 10D**) indicating that a structural diversion has emerged within the Seed N and Seed G seeded mouse amyloid deposits which was not present in the original *Drosophila* amyloids.

**Figure 10.**
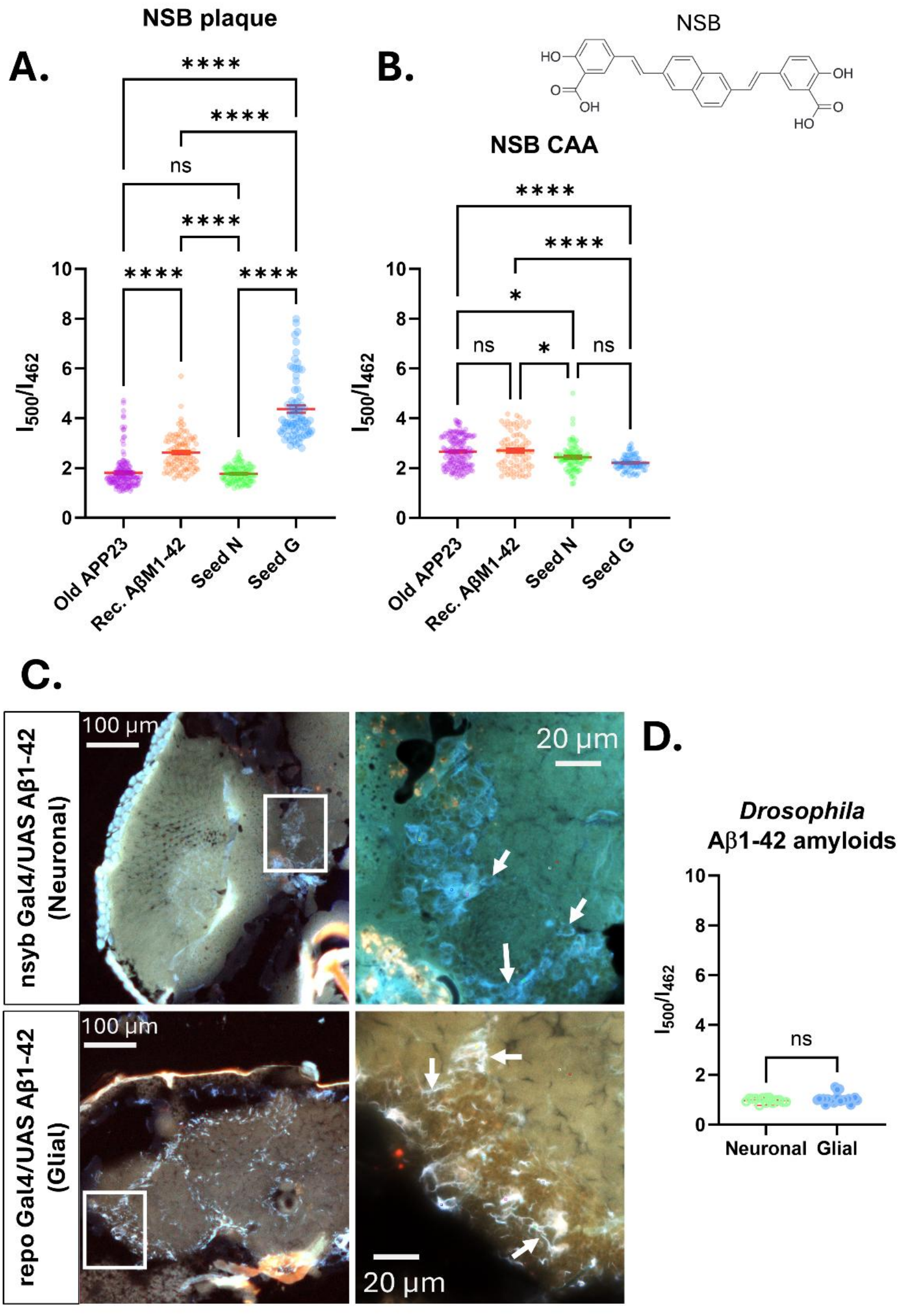
Amyloid spectral profiles of amyloid dye NSB by hyperspectral microscopy. **A.** Fluorescence ratiometric emission of NSB stained amyloids of seeded and old APP23 mice as reference, at 500 nm and 462 nm (I_500_/I_462_), from hyperspectral images of NSB stained plaque and **B.** CAA. **C.** Hyperspectral fluorescence micrographs of NSB stained *Drosophila* head sections of neuronal and glial expressors. The amyloid lesions (white squares) are magnified in the images to the right displaying the expected morphologies from the different genotypes as highlighted by arrows. **D.** Ratiometric emission of NSB stained amyloids of neuronal and glial *Drosophila* amyloids. An ordinary one-way ANOVA with Tukeýs multiple comparison test was performed in GraphPad Prism for statistical analysis, where *p < 0.05; **p < 0.01; ***p < 0.001; and ****p < 0.0001 and ns = non-significant.

## Discussion

*Drosophila melanogaster* is a powerful model organism for human disease research and up to 75% of human disease-associated genes have conserved homologs in the fly ^17^. The fly can also be used for direct expression of exotic pathogenic human proteins. To mimic Alzheimer´s disease we expressed a Aβ1-42 with a pre-proEnkephalin signal sequence in the fly CNS. Aβ1-42 is severely neurotoxic when expressed in neurons by the nsyb-Gal4 driver while glial expression by the repo-Gal4 driver is less toxic ^12^. While both fly models cause extensive Aβ1-42 amyloidosis and accumulate mature full length Aβ1-42 within the amyloid deposits ^12^, their respective amyloid fibrils appear different. We hypothesized that this structural difference was the basis for the different pathogenicity. By comparing Aβ1-42 fibril seeds originating from these two *Drosophila* models we aimed to pinpoint the basis for differential toxicity, propagation propensity and tissue tropism in the form of parenchymal plaque or CAA formations.

In our previous studies using pure recombinant Aβ fibrils as seeds in APP23 mice, the amount of induced amyloid plaque and CAA was strongly influenced by the inclusion of AβM1-42 in the seeds compared with non-inoculated age matched controls and seeds from pure Aβ1-40 ^3^. In this study we discovered that purified Aβ1-42 fibril seeds from *Drosophila* brain were active seeds for Aβ-amyloidosis in APP23 mice *in vivo* albeit present at low concentration. Fibrils formed *in vivo* from tg-mice and human brains have much higher specific seeding efficacy than recombinant or synthetic Aβ fibrils ^18^, and herein we found that *Drosophila* derived seeds (Isolate N and G) were active at 2 ng of total Aβ1-42. That Aβ-amyloid fibrils formed *in vivo* are more efficient seeds than recombinant material ^18^ is also true for prions composed of PrP ^19^. The fold and assembly of the *in vivo* polymorphs are selected for in a harsh environment comprised of cellular degradation systems with proteolytic activity by proteases, ubiquitinated proteasomal degradation, lysosomal and autophagic activity within neurons, and microglial activity of surrounding glial cells, as hypothesized by the Fändrich group ^20^. Interestingly it was shown that seeds from young APP/PS1 mice mainly containing Aβ42 showed higher specific seeding activity per Aβ monomer than seeds from older mice suggesting that immature amyloids are superior seeds likely due to less clustering displaying higher exposure of surface area ^21^. Soluble Aβ-amyloid seeds inducing strong amyloidosis in APP23 mice has been reported where as little as 0.0125 ng total Aβ from old (22-23 months) APP23 mouse were active as seeds ^22^. Hence the seeding activity given the amount derived from our 5 day old *Drosophila* homogenates (2 ng Aβ1-42) is not remarkable, but it is in the lower range of that of previous mouse derived Aβ-seeds applying between 0.55 - 4000 ng of total Aβ either i.c. or i.p. ^18^ ^23^ ^24^ ^25^ ^26^ ^3^. This comparison suggest that Aβ1-42 fibrils produced in *Drosophila* are of comparable seeding potency as Aβ-seeds derived from tg-mice.

After we amplified the seeds from *Drosophila* by *in vitro* seeding of monomeric recombinant AβM1-42, and thereafter inoculated APP23 mice with a higher amount of total Aβ1-42 (440 ng) (containing predominantly recombinant AβM1-42), the amplified seeds (Seeds N and G) were highly active, especially Seed N, even more so than pure recombinant AβM1-42 seeds formed by spontaneous aggregation. The extent of amyloidosis suggested that nascent Aβ1-42 amyloid strains were induced by seeds originating from the *Drosophila* derived seeds. Comparing the results from our study with previous studies clearly reveal that the extent of amyloidosis induced herein was more pronounced than that described before, including from our own work ^3^. The Jucker lab in their first study to use APP23 as a host for Aβ-fibril seeding did not find appreciable seeding activity by synthetic Aβ1-42 seeds ^18^. In that study they found tiny plaque located proximal to the residual inoculum which appeared trapped in a large mass at the injection site of the hippocampus. This was concluded to be an unsuccessful seeding experiment given that 100-fold less Aβ seeds originating from mouse and human brain tissue was exceptionally effective in seeding, showing amyloidosis spread out throughout the mouse brain progressing from the hippocampus ^18^. Their setup was based on stereotactic injection of 2.5 µL of material into the hippocampus of a total of 1250 ng Aβ1-42. The seeds were prepared from synthetic Aβ1-42 fibrils aged for several days. Our setup is based on midbrain direct hand-held injection of 20 µL material totaling 440 ng Aβ1-42, of rather early fibril seeds at the kinetic plateau (12 h of incubation) of the fibril formation process rendering less clustered fibrils. The Prusiner lab, by Stöhr and coworkers, in APP23 as a host, found extensive amyloid plaque formations from both Aβ1-40, Aβ1-42 synthetic fibril seeds ^27^ ^28^, however a significantly larger amount of fibril seeds were used (17 and 28-fold higher) than in our study. These previous studies did not elaborate on the formation of CAA in inoculated mice albeit CAA was present judging from micrographs in the paper. It should also be noted that the Stöhr studies used longer incubation times after seeding (11 months) ^27^ ^28^ rendering a higher background of age dependent spontaneous formation of CAA in the APP23 model.

The amplification step by making seeds from recombinant Aβ pre-seeded with the *Drosophila* seeds appeared to render highly active seeds with distinct activities dependent on if the original seeds were prepared from neuronal expressed or glial expressed Aβ1-42 fibrils in the fly brain. That two different Aβ-amyloid nascent strains formed were mainly evident from the differing seeding activity within the host mice and could not directly be distinguished in efficacy *in vitro* by the ThT seeding assay. Amplified seeds from Isolates N and G with homologous recombinant substrates were however more active in seeding AβM1-40+AβM1-42 co-fibrillation than pure recombinant AβM1-40+AβM1-42 seeds [cf. s**Fig. 1** and ^3^). *In vivo,* Seed N was the most active in inducing amyloidosis throughout the entire APP23 mouse brain with large amounts of hippocampal amyloid plaque and CAA. What further strengthened the notion of separate nascent strain behavior was deduced from LCO staining of amyloid plaque in the seeded mice. Seed N seeded mice showed elevated qFTAA staining of plaque cores and corona compared to mice inoculated with Seed G seeds. Surprisingly the opposite staining pattern of nsyb-Gal4/UAS Aβ1-42 and repo-Gal4/UAS Aβ1-42 amyloids were observed within the *Drosophila* brain from which the parental seed originated (**Fig. 1 and sTable 1**) ^12^ ^13^. This result argues against conformational templating of the parental seed from the fly brain because LCO staining of the donor and host has previously from human and mouse derived Aβ seed material directly reflected each other ^29^ ^30^. Likewise different Seed N and Seed G seed-dependent staining patterns of APP23 amyloid plaques were also detected by spectral differences from the NSB amyloid dye, while the original Aβ-amyloids within the *Drosophila* brains were indistinguishable. These results further confirm that structural templating did not occur directly from the parental seeds. Our experiments hence suggest that evolution of novel Aβ-amyloid polymorphs propagated within the mouse brain. Hence Aβ-amyloids appear to be remarkably malleable. It is possible that such selection mechanisms are also occurring in Alzheimer’s disease patients and may result in adapted novel fibril polymorphs hard to detect and clear by current medical practices. An elegant mechanism was recently published of how mammalian PrP-prions displayed properties of structural ensembles where conformational selection and conformational adaptation occur when evolving new strains able to cross species barriers ^31^. It is tempting to speculate that similar processes operate also for Aβ-amyloids. Further studies of the determinants of *in vivo* propagation of Aβ-amyloid polymorphs are necessary to understand these mechanisms.

## Materials and methods

### Transgenic *Drosophila* and isolation of Aβ1-42 seeds therefrom

1000 transgenic flies (nsyb-Gal4/UAS-Aβ1-42) expressing Aβ1-42 in neurons were collected from the cross between the nsyb-Gal4 line and UAS-Aβ1-42 reporter line. Likewise, 1000 transgenic flies (repo-Gal4/UAS-Aβ1-42) expressing Aβ1-42 in glial cells were collected from the respective cross between the driver line and reporter line. Fly heads were separated at the adult age of 5 days from each respective transgenic line and were homogenized with a micro pestle homogenizer in extraction buffer. The homogenized solutions were centrifuged at 4 °C at 3000 g for 15 min to remove the exoskeleton. After centrifugation, the supernatant was collected for centrifugation at 100,000 g to isolate Aβ1-42 aggregates. The supernatant was then removed, and the pellet containing Aβ1-42 aggregates was washed and resuspended in the extraction buffer. The homogenates were named Isolate N (nsyb-Gal4/UAS-Aβ1-42) and Isolate G (repo-Gal4/UAS-Aβ1-42) respectively. Extraction buffer: 50 mM HEPES pH 7.3, 5 mM EDTA, protease inhibitor cocktail (Thermo Fisher). The total concentration of Aβ1-42 was determined by solubilization of the Isolate N and Isolate G fractions in 5 M GuHCl and applying the meso scale discovery (MSD) immunoassay in comparison with standards provided by the manufacturer, as described previously ^12^.

**Recombinant AβM1-42 and AβM1-40** expressed in *E.Coli* from a plasmid from the Linse lab ^32^ producing Aβ-peptides containing an N-terminal Met residue were produced following the protocol from Sandberg and Nyström ^33^. Hence, we abbreviated these recombinant Aβ-peptides AβM1-42 and AβM1-40.

### Seeding with isolated *Drosophila* derived seeds

Isolate N and Isolate G seeds were amplified with 5 µM monomeric recombinant Aβ1-42. 10% volume-wise Isolate seed from the fly head homogenates were added to a 100 µL solution for the amplification. The solution was incubated for 12 hours at 37°C in quiescent condition in a half-area 96-well plate (Corning 3880). After fibrillation, the amplified seeds were named Seed N and Seed G.

After fibrils had formed, the samples were sonicated for 6 minutes 1 minute on, 1 minute of and amplitude 30 %. These samples were frozen in liquid nitrogen was used for inoculations in mice and seeding kinetics *in vitro,* and TEM imaging.

**Fibril formation** of AβM1-42 and AβM1-40 were conducted in 5 µM concentration of peptide as described in Parvin et al. 2025 ^3^. 100 µL of 5 µM AβM1-42 and AβM1-40 monomers were incubated in quiescent conditions at 37°C in a half area 96 well plate (Corning 3880) until fibrillation was complete. Plate reader setup: samples were supplemented with 2 µM ThT, and fluorescence data was collected every 15 min using 440 nm excitation and 480 nm emission. Shaking conditions for 10 min between measurement cycles.

### Transmission electron microscopy

Samples (5 µl) of Seed N and Seed G were placed on TEM grids (400 mesh) (Ted Pella Inc.) for 2 min. Grids were washed with 5 µl milli-Q water and were thereafter stained with 5 µl of 2 % uranyl acetate in water for 30 s. Grids were blotted dry using a filter paper and were dried at room temperature. Imaging was performed using a Jeol JEM1400 Flash TEM operating at 80 keV equipped with a digital camera.

### LCO and NSB staining of amyloid

Brains from different recombinant seed inoculated and non-inoculated mice were flash-frozen and sectioned into 10 μm thick cryosections. These sections were fixed using a sequential ethanol treatment (96% and 70% v/v, 10 minutes each), followed by rehydration in distilled water and phosphate-buffered saline (PBS, pH 7.4, 10 minutes each). Subsequently, the tissue was incubated with different LCO solutions for 30 minutes. Following the incubation, tissue samples were rinsed with PBS three times and then soaked in PBS for five minutes. The tissue sections were air-dried before being mounted with a fluorescence mounting medium and coverslip #1. The LCOs were obtained from the Nilsson lab.

LCOs were prepared as a 1 mg/mL stock solution by dissolving them in 2 mM sodium hydroxide (NaOH) in distilled water (dH2O). This solution contained 1.8 mM qFTAA and 1.1 mM hFTAA. The LCO stock was stored at 4°C for subsequent use. For amyloid load quantification, hFTAA was diluted to 1:1392, giving a final concentration of 790 nM. Upon completion of the staining protocol, the tissue samples were embedded in Vectashield containing DAPI. For LCO dual staining of mouse brain sections, qFTAA and hFTAA were diluted to 1:10,000 and 1:1,392, respectively, and combined in a 2:1 ratio. The resulting staining solution contained 120 nM qFTAA and 262 nM hFTAA. After staining, tissue samples were mounted with DAKO fluorescence mounting medium.

Mouse brain sections were also stained with the amyloid dye NSB ^16^. NSB was made as a stock solution of 1 mM in DMSO. The stock was diluted to a final concentration of 1 µM in PBS used during staining. Tissue samples were stained following the LCO staining protocol.

Frozen sections (10 µm) from adult *Drosophila* brains (incubated at 29 °C for 5 days post eclosure, female nsyb-Gal4/UASAβ1-42 and repo-Gal4/UASAβ1-42) were made using previous established protocols in the lab ^34^ ^12^ and were stained using the combined LCOs and with and NSB as described above.

### LCO and antibody co-staining

To image Aβ plaques, mouse brain sections were immunostained with 4G8 and 12F4 antibodies targeting Aβ epitopes 18-22 and 36-42, respectively. Both antibodies were diluted 1:300 before application. To visualize smooth muscles in the blood vessel, α-smooth muscle actin antibody was used with a dilution factor of 1:300. Alexa Fluoro 488 and Alexa Fluoro 594 were used as secondary antibody at a dilution of 1:200. For co-staining with LCOs, tissue sections were fixed in 70% ethanol at 4°C for 3 minutes after equilibration at room temperature for 30 minutes. Subsequent rehydration steps involved incubation in distilled water for 2×2 minutes and in phosphate-buffered saline (PBS) for 10 minutes. Nonspecific binding was blocked with 5% goat serum in PBS containing 0.1% Tween-20. Primary antibody incubation was performed overnight at 4°C, followed by PBS-T washes for 3×10 minutes. Alexa Fluor 594 secondary antibody was then applied for 1 hour at room temperature, followed by additional 3×10 minutes PBS washes. Finally, LCOs were applied and incubated for 30 minutes. After incubation, the sections were three times with PBS and mounted with vectashield.

### Confocal fluorescence microscopy

Tissue sections stained with LCO, DAPI, and antibodies were imaged using a Zeiss LSM780 confocal microscope equipped with a Plan-Apochromat 20x/0.8 M27 objective and a frame size of 1024×1024 pixels. Tissue sections stained with hFTAA and DAPI were imaged for amyloid load quantification using a 405 nm diode laser and a 458 nm Argon laser for excitation. Images of the middle slices of the aggregates, where hFTAA and DAPI signals were strongest, were captured in Snap mode. Tissue sections stained with hFTAA, 4G8, 12F4, and α-smooth muscle actin antibodies were imaged as a z-stack. Argon laser lines at 488 nm and HeNe 594 nm were used to excite the Alexa Fluor 488 and Alexa Fluor 594 secondary antibodies, respectively.

### Hyperspectral microscopy

Mouse and *Drosophila* brain sections were imaged with a LEICA DM6000 B microscope equipped with a spectral camera (Applied Spectral Imaging, Israel). Images were acquired with a 20x objective excited at a 436 nm long-pass excitation filter (436/20 (ET436/20X T455lp ET460lp). For the LCO I_500_/I_540_, I_500_/I_588_ ratio metric plots of emission intensity were recorded. Sections stained with NSB were imaged using excitation at 405 nm (405/20 (ET405/20X T425lpxr ET460lp), whereafter I_500_/I_462_ emission intensity ratios were obtained.

### Mouse experiments

Experiments on mice were performed at Linköping University and approved by the animal ethics committee #10925-2020, #13028-2021.

APP23 mice ^2^ were originally purchased from Jackson lab, strain 030504 for breeding and were housed in the center for biological resources animal facility at Linköping University. Heterozygote mice were used in the experiments.

Mice were subcutaneously injected with carprofen 5 mg/kg and buprenorphine 0,05 mg/kg before sedation with isoflurane. 20 µl of the inoculate was intracranially administered to each mouse by free hand injection, essentially as described in ^35^ but without constraining device since the mice were pretreated with analgesia and anesthesia. In short, a 1 ml syringe was filled with the inoculum of interest. A gauge 26, 0.375 inch long needle with a needle stopper allowing a penetrance of 3 mm was used to administer the inoculum to the midbrain of the mouse. Mice were inoculated at 3 months (14-18 weeks) and sacrificed 6 months (26 weeks) post inoculation.

## Supporting information

BioRXiv Suporting information

## Acknowledgements

We thank Stefan Thor for development of nsyb-Gal4 and UAS-Aβ1-42 *Drosophila* and Walker S Jackson for advice with mouse experiments. We thank Peter Nilsson for LCO dyes and Therese Klingstedt for advice on immunostaining. Xiongyu Wu from the LiU-Neuro organic synthesis platform is acknowledged for synthesis of NSB. We thank Sara Linse for the kind gift of the plasmid for recombinant Aβ expression. We also acknowledge Linköping University Center for Biological resources for animal handling, and ProLinC core facility and the LiU microscope core facility for instrumentation access. The study was funded by grants from the Swedish Brain Foundation (ALZ2022-0004; FO2025-0102; FO2026-0042), the Swedish research council (2023-03931), and Gustav V and Drottning Victorias Foundation.

## Supporting information

**sTable 1.**
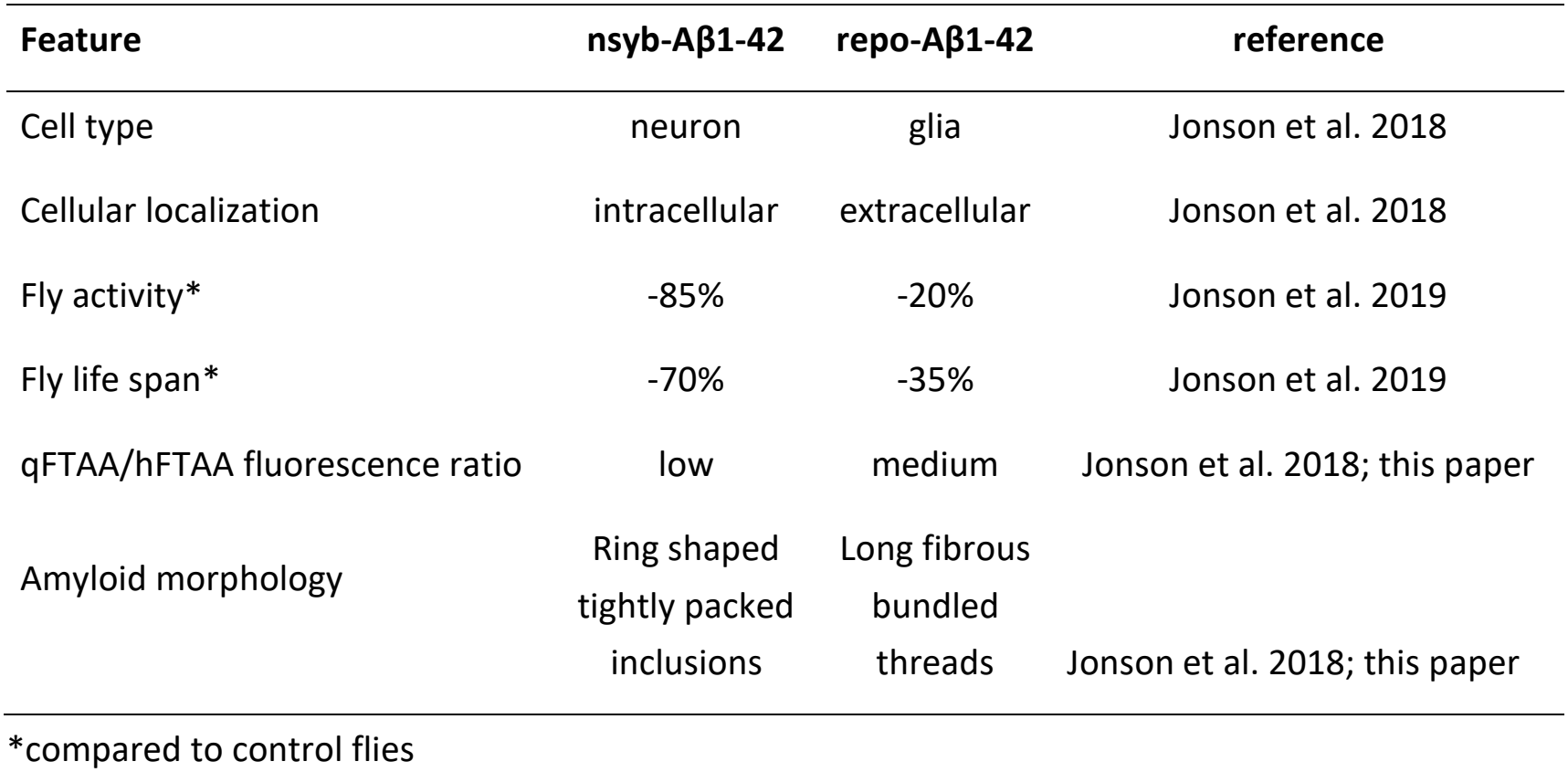
Comparison of *Drosophila* Gal4-nsyb/UAS-Aβ1-42 and Gal4-repo/UAS-Aβ1-42 phenotypes and amyloids

**SFigure 1.**
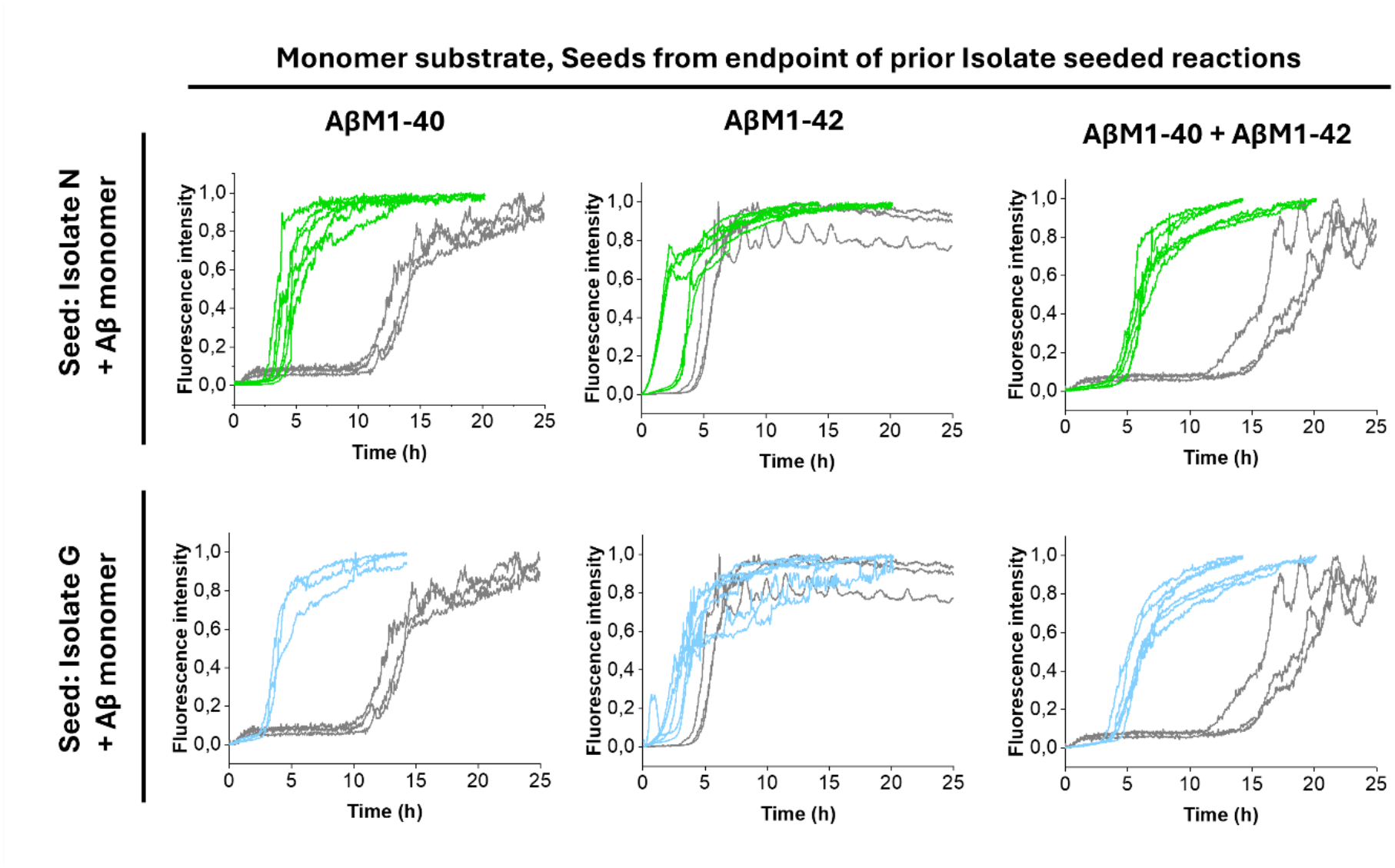
Amyloid fibril formation kinetics using amplified seeds from Isolate N and Isolate G with homogenous recombinant Aβ monomer substrates as in the subsequent reactions in the figure. Fibril formation was monitored by ThT fluorescence using monomeric recombinant AβM1-40, AβM1-42, and AβM1-40+AβM1-42 (75% Aβ1-40 + 25% Aβ1-42) at 5 µM total peptide concentration for each. Unseeded reactions are shown as grey lines and are reproduced from Parvin et al. 2025. Colored traces (green for Isolate N amplified by monomer and blue for Isolate G amplified by monomer) are overlayed showing 1 % seeded reactions with seeds from preformed amplified fibrils. ThT fluorescence was normalized for the peak intensity for each trace.

**SFig 2.**
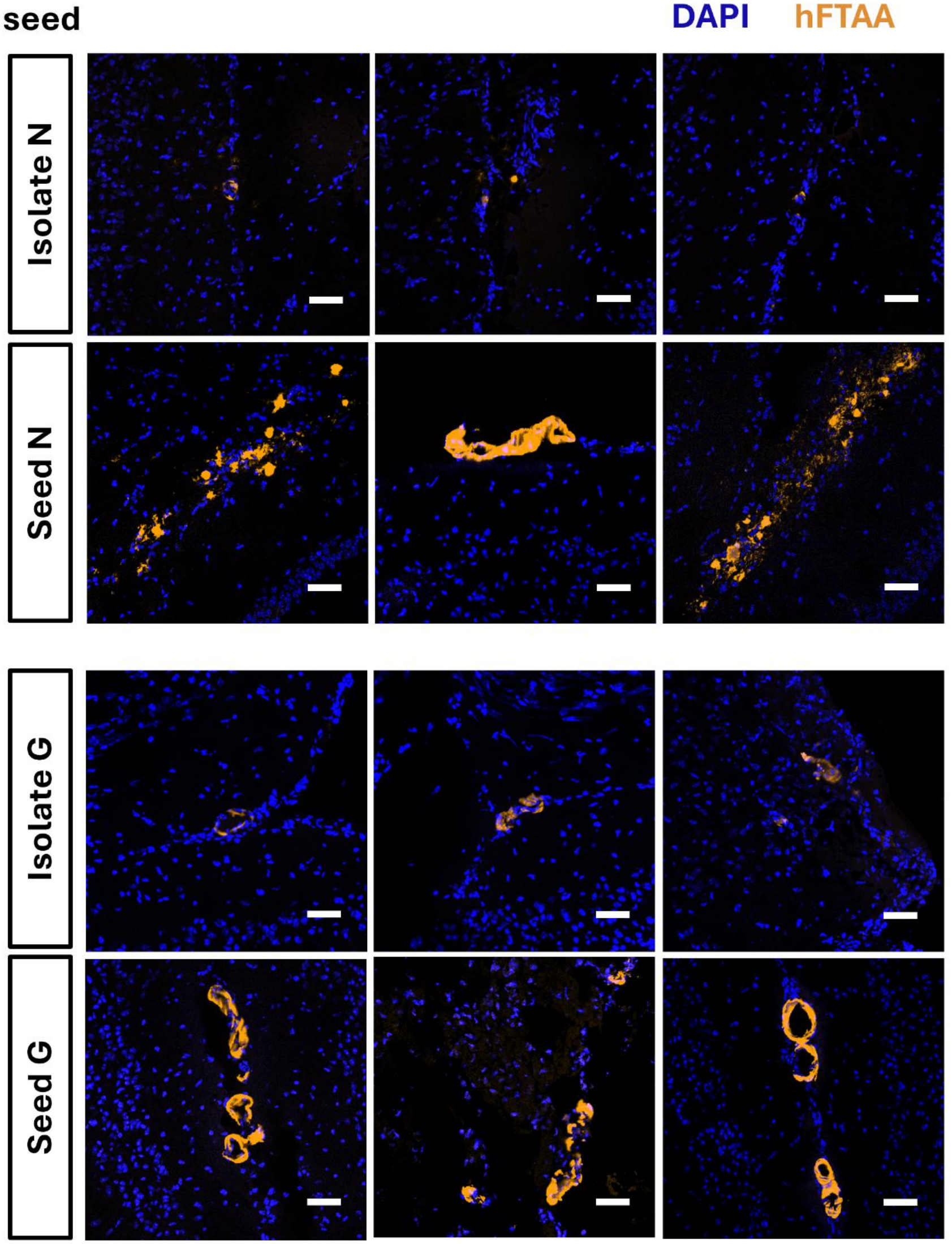
Amyloid aggregates in APP23 seeded with Isolate N and Isolate G or Seed N and Seed **G.** Fluorescence micrographs of histological sections of representative brains from APP23 mouse inoculated with Isolate or amplified Seeds. Sections were stained with hFTAA for amyloid (orange) and DAPI (pale blue) for cell nuclei. Images are representative to illustrate the much higher amyloid load for amplified Seeds compared to Isolate seeds used for the basis of quantification in main text Fig. 6. Scale bars represent 50 μm.

**SFig. 3.**
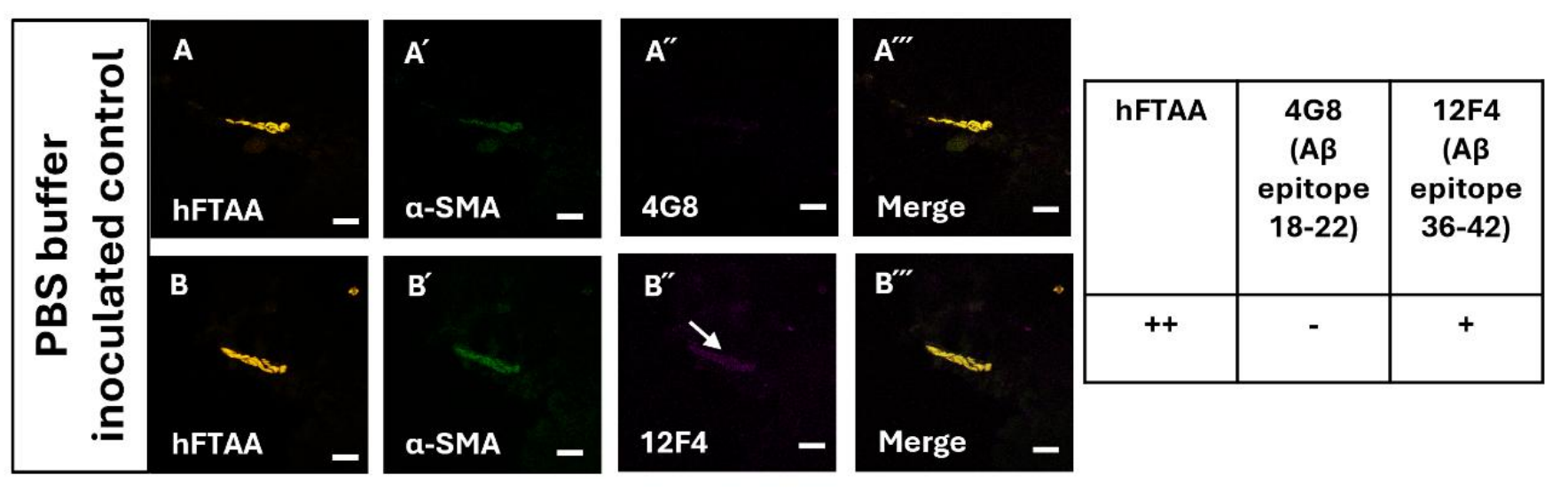
LCO and Aβ-antibody staining of CAA from PBS buffer inoculated young APP23 mice (9 mo). Sections from PBS inoculated control APP23 mice (3 mo + 6 mo post inoculation) were stained with 4G8 and 12F4 antibodies along with LCO (hFTAA). α-smooth muscle actin antibody was used to visualize the vascular wall. Top panels (A-A’’’) display staining with the hFTAA, 4G8 and α-smooth muscle actin antibody, while the bottom panels (B-B’’’) show staining with the hFTAA, 12F4 and α-smooth muscle actin antibody. A white arrow indicates the 12F4 antibody staining. Panels A’’’-B’’’ provide merged views of all stains. Scale bars represent 50 µm. The table summarizes overall signal intensity, with “++” denoting high intensity and “+” indicating positive intensity, and “-” signifying no staining.

**SFig. 4.**
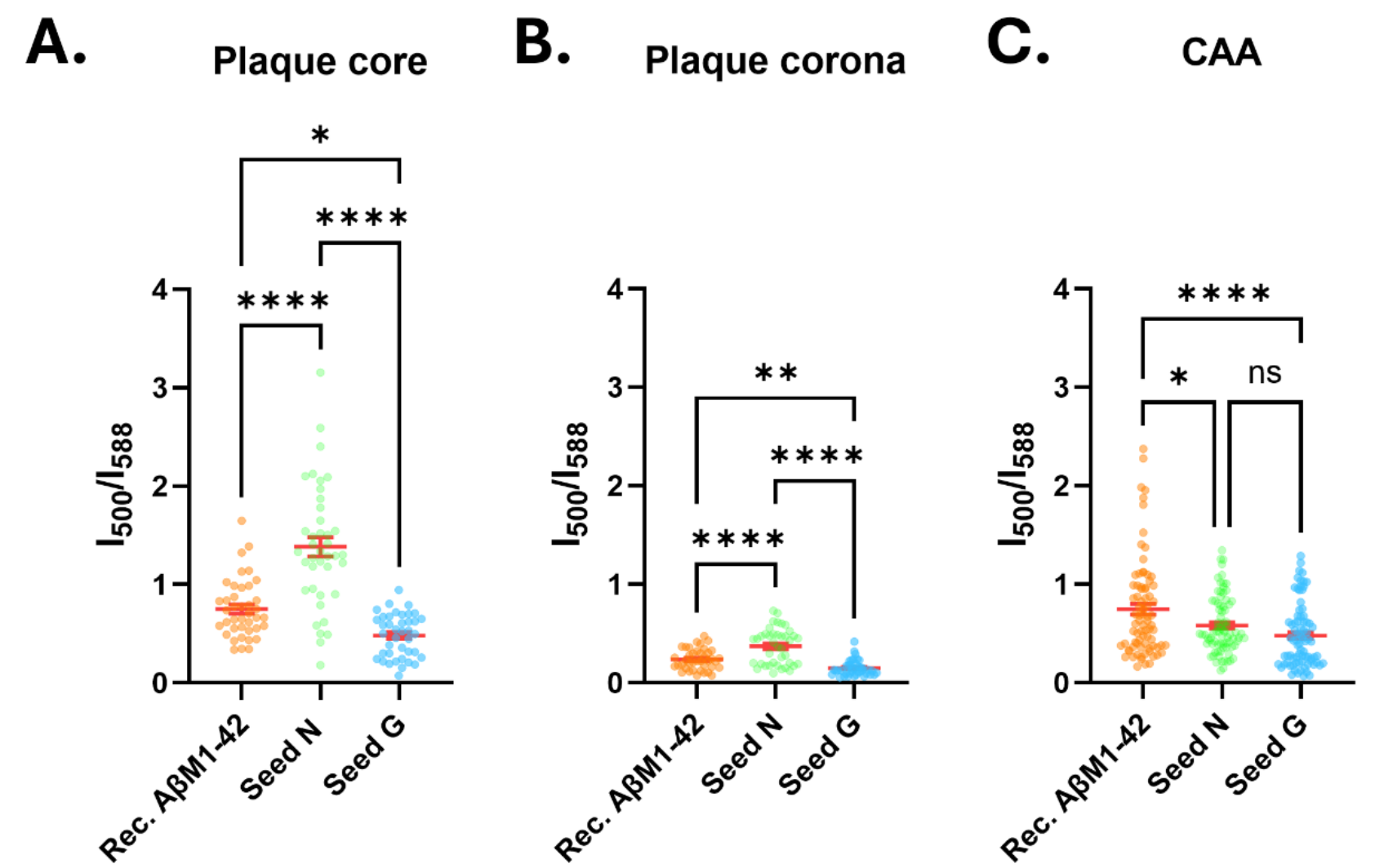
Amyloid polymorph profiles in seeded APP23 by LCO hyperspectral microscopy. Fluorescence intensity ratiometric plots of LCO stained amyloid plaque and CAA (qFTAA and hFTAA) from the region of interest (ROI) from **A.** plaque cores and **B**. corona, and **C.** CAA, from pure recombinant Aβ1-42 fibril seeds and seeded with Seed N and Seed G seeds. All mice were 9 Mo. The error bars represent SEM. The ratio of intensities at 500 and 588 nm (I_500_/I_588_), where 500 nm represents qFTAA emission and 588 nm represents hFTAA emission, respectively. An ordinary one-way ANOVA with Tukeys test was performed in GraphPad Prism for statistical analysis, where *p < 0.05; **p < 0.01; ***p < 0.001; and ****p < 0.0001 and ns = nonsignificant.

## Notes

### Competing Interest Statement

The authors have declared no competing interest.

