## Supplementary material for "Cross-Species Propagation of Aβ-Amyloids Reveals Conformational Adaptation and Distinct Cerebral Deposition Phenotypes": BioRXiv Suporting information

** Corresponding authors: sofie.nystrom@liu.se and per.hammarstrom@liu.se*

**sTable 1**. Comparison of *Drosophila* Gal4-nsyb/UAS-Aβ1-42 and Gal4-repo/UAS-Aβ1-42 phenotypes and amyloids

| Feature | nsyb-Aβ1-42 | repo-Aβ1-42 | reference |
| --- | --- | --- | --- |
| Cell type | neuron | glia | Jonson et al. 2018 |
| Cellular localization | intracellular | extracellular | Jonson et al. 2018 |
| Fly activity* | -85% | -20% | Jonson et al. 2019 |
| Fly life span* | -70% | -35% | Jonson et al. 2019 |
| qFTAA/hFTAA fluorescence ratio | low | medium | Jonson et al. 2018; this paper |
| Amyloid morphology | Ring shaped tightly packed inclusions | Long fibrous bundled threads | Jonson et al. 2018; this paper |

*compared to control flies

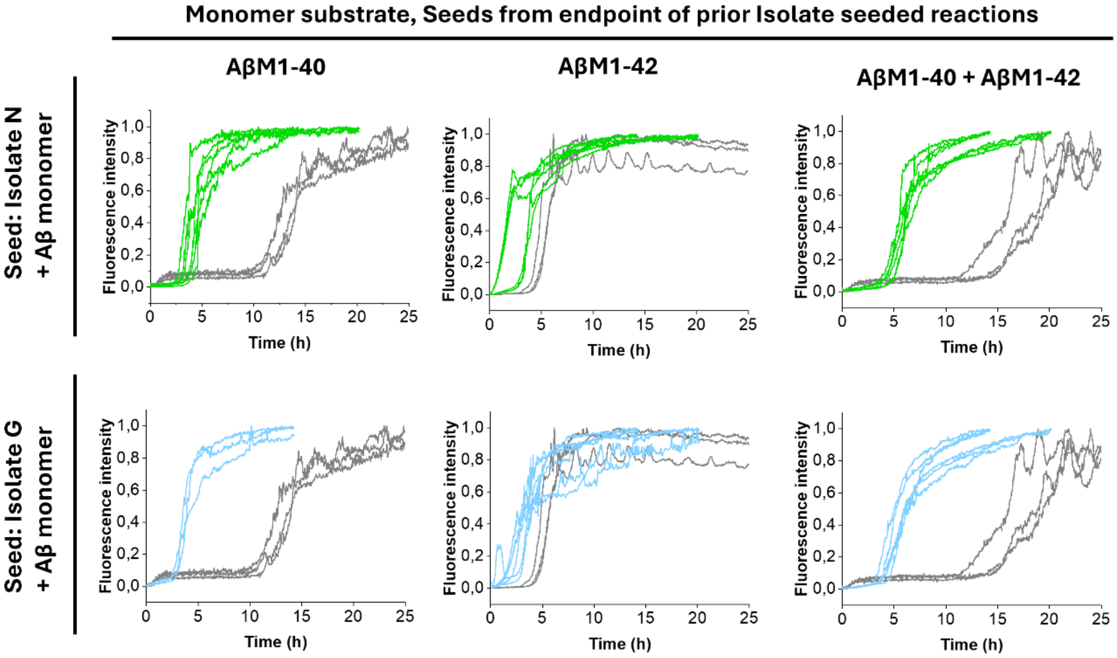


**SFigure 1. Amyloid fibril formation kinetics** using amplified seeds from Isolate N and Isolate G with homogenous recombinant Aβ monomer substrates as in the subsequent reactions in the figure. Fibril formation was monitored by ThT fluorescence using monomeric recombinant AβM1-40, AβM1-42, and AβM1-40+AβM1-42 (75% Aβ1-40 + 25% Aβ1-42) at 5 µM total peptide concentration for each. Unseeded reactions are shown as grey lines and are reproduced from Parvin et al. 2025. Colored traces (green for Isolate N amplified by monomer and blue for Isolate G amplified by monomer) are overlayed showing 1 % seeded reactions with seeds from preformed amplified fibrils. ThT fluorescence was normalized for the peak intensity for each trace.

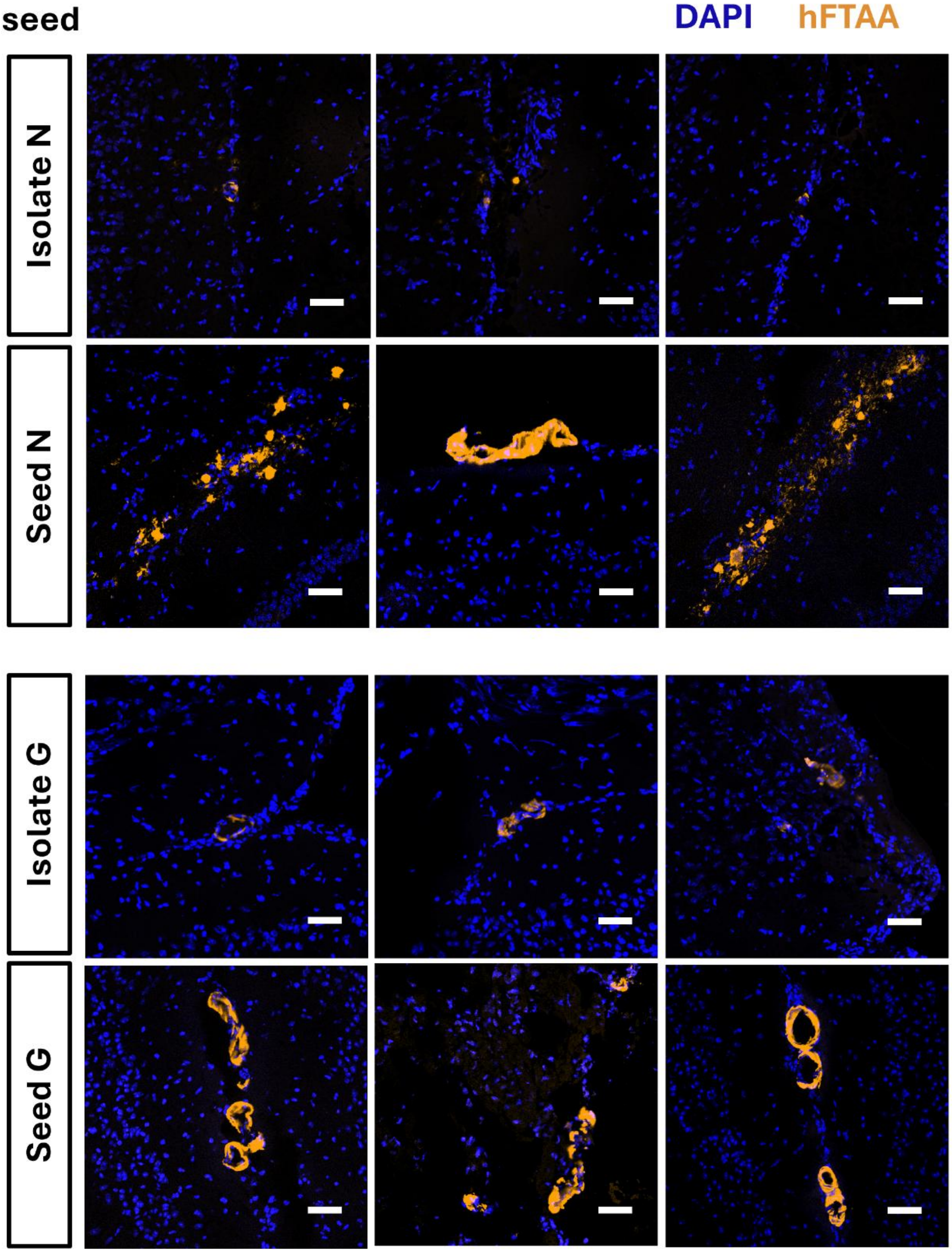



**SFig 2. Amyloid aggregates in APP23 seeded with Isolate N and Isolate G or Seed N and Seed G.** Fluorescence micrographs of histological sections of representative brains from APP23 mouse inoculated with Isolate or amplified Seeds. Sections were stained with hFTAA for amyloid (orange) and DAPI (pale blue) for cell nuclei. Images are representative to illustrate the much higher amyloid load for amplified Seeds compared to Isolate seeds used for the basis of quantification in main text **Fig. 6.** Scale bars represent 50 μm.

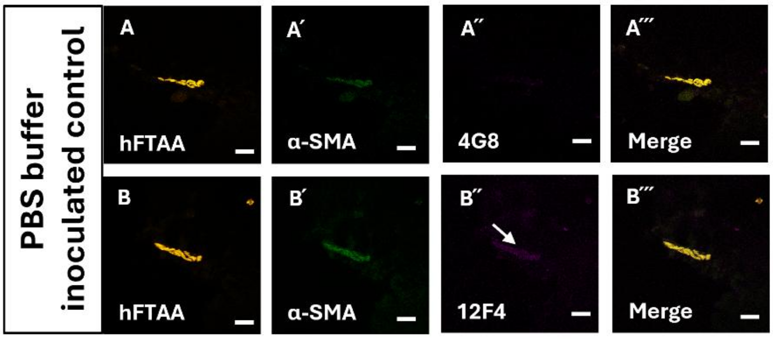


| hFTAA | 4G8 (Aβ epitope 18-22) | 12F4 (Aβ epitope 36-42) |
| --- | --- | --- |
| ++ | - | + |

**SFig. 3. LCO and Aβ-antibody staining of CAA from PBS buffer inoculated young APP23 mice (9 mo).** Sections from PBS inoculated control APP23 mice (3 mo + 6 mo post inoculation) were stained with 4G8 and 12F4 antibodies along with LCO (hFTAA). α-smooth muscle actin antibody was used to visualize the vascular wall. Top panels (A-A´´´) display staining with the hFTAA, 4G8 and α-smooth muscle actin antibody, while the bottom panels (B-B´´´) show staining with the hFTAA, 12F4 and α-smooth muscle actin antibody. A white arrow indicates the 12F4 antibody staining. Panels A´´´-B´´´ provide merged views of all stains. Scale bars represent 50 μm. The table summarizes overall signal intensity, with "++" denoting high intensity and "+" indicating positive intensity, and "-" signifying no staining.

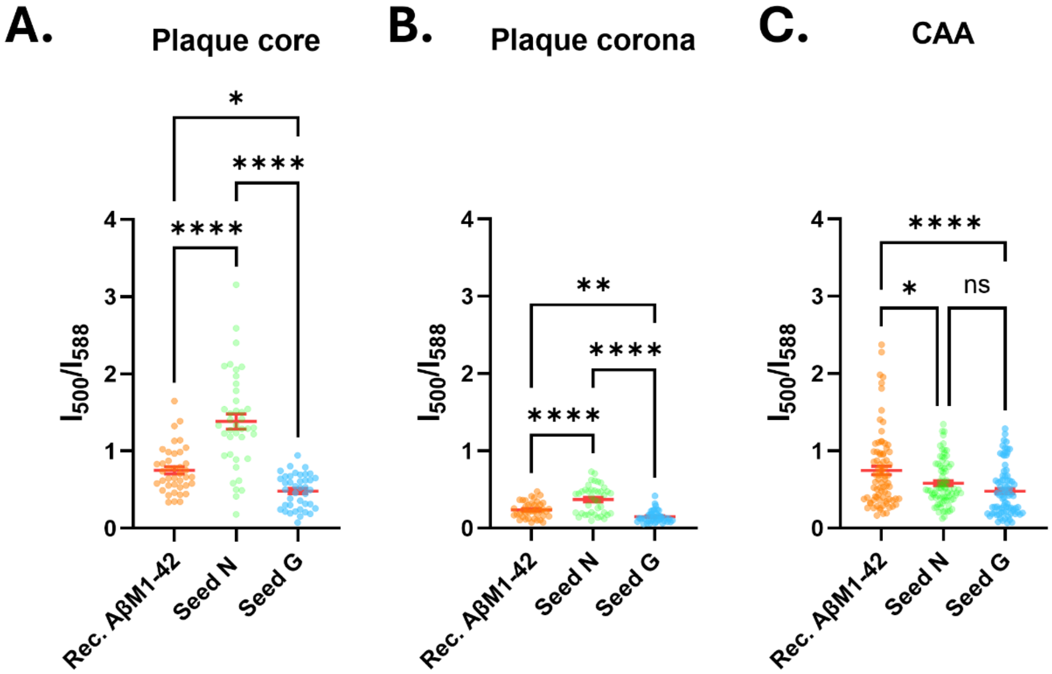


**SFig. 4. Amyloid polymorph profiles in seeded APP23 by LCO hyperspectral microscopy.** Fluorescence intensity ratiometric plots of LCO stained amyloid plaque and CAA (qFTAA and hFTAA) from the region of interest (ROI) from **A.** plaque cores and **B**. corona, and **C.** CAA, from pure recombinant Aβ1-42 fibril seeds and seeded with Seed N and Seed G seeds. All mice were 9 Mo. The error bars represent SEM. The ratio of intensities at 500 and 588 nm ($I_{500}/I_{588}$), where 500 nm represents qFTAA emission and 588 nm represents hFTAA emission, respectively. An ordinary one-way ANOVA with Tukeys test was performed in GraphPad Prism for statistical analysis, where $*p < 0.05$; $**p < 0.01$; $***p < 0.001$; and $****p < 0.0001$ and ns = nonsignificant.
